# Irs1 and Irs2 in osteoprogenitor cells are integral for long bone growth and cortical bone mass

**DOI:** 10.64898/2026.12.16.774534

**Authors:** Victoria E DeMambro, Jennifer Daruzska, Li Tian, Vivin Karthik, Victoria Van Berlo, Kasey E Smith, Madhura P Nijsure, Daniel J Brooks, Mary L Bouxsein, Yunping Qiu, Irwin J Kurland, Shaodong Guo, Lauren E Ball, Sven Enerback, Clifford J Rosen, Anyonya R Guntur

## Abstract

Irs1 and Irs2 are critical adaptor proteins involved in signaling downstream of insulin and/or IGF-1 receptors. Irs2 has been shown to compensate for Irs1 in several tissues. Foxk2, a downstream transcriptional regulator of insulin/IGF-1 signaling, plays a role in cellular metabolism, but whether it is involved in skeletal development remains unclear. To elucidate the role of Irs1 and Irs2 in skeletal development independent of global deletion effects, conditional deletions in limb bud mesenchyme utilizing a *Prrx1^Cre^* driver crossed with floxed alleles of *Irs1* (*Irs1^cko^*)*, Irs2* (*Irs2^cko^*) and *Irs1*/*Irs2* (*Irs1/2^cko^*) were created. Mutant and control mice were analyzed for body composition, skeletal morphology, glucose homeostasis, bone microarchitecture, histology and serum metabolomics. Aged mice underwent metabolic cage analysis, ITT/GTTs and DEXA scanning. *Foxk2^-/-^* femurs were assessed using µCT. At 16 weeks, *Irs1^cko^* mice exhibited decreases in body weight, fat mass, femoral aBMD, length and cortical bone mass. *Irs2^cko^* mice were less affected. *Irs1/2^cko^* mice displayed a 50% reduction in body weight and a 60% reduction in femoral aBMD, length and cortical bone mass. Histological and morphological observations revealed malformed distal areas, impaired growth plate formation and lack of secondary ossification centers. Metabolomics revealed alterations in amino acid metabolism in *Irs1/2^cko^* mice. Aged *Irs1^cko^* mice exhibited decreased body weight, energy expenditure, aBMD and insulin sensitivity, while *Irs2^cko^* mice remained relatively unaffected. *Foxk2^-/-^* mice exhibited a cortical bone phenotype similar to *Irs1^cko^* mice. These findings reinforce that Irs1 and Irs2 are integral to skeletal development and impact amino acid metabolism, potentially involving Foxk2-mediated transcriptional regulation.

## 1. Introduction

Insulin and insulin-like growth factor-1 (IGF-1) signal through the insulin receptor (IR) and IGF-1 receptor (IGF1R), respectively, activating phosphatidylinositol 3-kinase (PI3K) and mitogen-activated protein kinase (MAPK) pathways [1, 2]. Both pathways are important regulators of osteoblast proliferation, differentiation, and metabolism [3–7]. Insulin receptor substrates 1 and 2 (IRS1 and IRS2) are the major scaffolding proteins linking activated IR and IGF1R to downstream signaling. Global deletion of *Irs1* in mice results in reduced body size, longitudinal bone growth, and bone mass due to impaired bone formation and resorption [8, 9], whereas *Irs2* deletion produces a less severe osteopenic phenotype characterized by decreased bone formation and increased bone resorption [10]. Irs1 is also required for normal fracture repair and contributes to the anabolic response to PTH [11, 12].

Irs1 and Irs2 also have overlapping metabolic functions. *Irs1^-/-^* mice exhibit mild insulin resistance and compensatory hyperinsulinemia, whereas *Irs2^-/-^* mice develop progressive insulin resistance and glucose intolerance associated with impaired peripheral insulin signaling and β-cell compensation [13, 14]. Importantly, increased Irs2 signaling occurs in the absence of Irs1 in liver, skeletal muscle, bone marrow stromal cells, and osteoblasts, suggesting that Irs2 can partially compensate for loss of Irs1 [15, 16]. Because combined global deletion of *Irs1* and *Irs2* is embryonically lethal [13], the skeletal consequences of disrupting both pathways within osteoprogenitors has not been studied.

Forkhead box (Fox) transcription factors are important downstream mediators of PI3K signaling. FoxO1, FoxO3, and FoxO4 are phosphorylated by Akt in response to insulin/IGF-1 signaling, promoting their nuclear exclusion and cytoplasmic retention [17]. Consistent with an important role in bone, deletion of FoxO1/3/4 in osteoprogenitors increases bone formation through mechanisms involving Wnt/β-catenin signaling [18]. More recently, *forkhead*/*winged helix* transcription factors (Foxk1 and Foxk2) have emerged as metabolically regulated Fox transcription factors that respond in the opposite direction to FoxO signaling. That is, insulin and IGF-1 signaling promotes the translocation of Foxk1 and Foxk2 from the cytoplasm to the nucleus through PI3K-Akt/mTOR-dependent mechanisms [19, 20]. Foxk1/2 promote aerobic glycolysis while suppressing fatty acid oxidation and mitochondrial metabolic programs [19]. Osteoblast-specific deletion of *Foxk1* results in low bone mass due to impaired osteoblast function [21], whereas the skeletal role of *Foxk2* remains unknown.

Thus, to elucidate the role of these scaffolding proteins in skeletal development and whole-body metabolism independent of global effects of deletion, and the noted compensation, conditional deletions in the limb bud mesenchyme utilizing the *Prrx1^Cre^* transgenic strain crossed with floxed alleles of *Irs1* (*Irs1^cko^*)*, Irs2* (*Irs2^cko^*) and *Irs1*/ *Irs2* (*Irs1/2^cko^*) were created. Targeting osteoprogenitors in the appendicular skeleton we report here for the first time on the skeletal and whole-body effects of conditional deletion of *Irs1*, *Irs2* and *Irs1/Irs2*. Furthermore, we provide preliminary bone phenotype data on a global deletion of the downstream transcription factor Foxk2.

## 2. Materials and Methods

### 2.1 Animals

The floxed *Irs1* and *Irs2* mouse strains were kindly shared with us by Lauren Ball, developed in the lab of Morris White and described previously [22]. *Prrx1^Cre^-Irs1^fl/fl^* (*Irs1^cko^*), *Prrx1^Cre^-Irs2^fl/fl^* (*Irs2^cko^*) and the double *Prrx1^Cre^-Irs1^fl/fl^/Irs2^fl/fl^* (*Irs1/2^cko^*) mice were then generated by mating these homozygous mouse strains to the B6.Cg-Tg(*Prrx1^cre^*)1Cjt/J strain (The Jackson Laboratory, stock # 005584) [23]. Littermate mice homozygous for the respective floxed alleles were utilized as controls (*WT*). *Foxk2^-/-^* mice were generated in the lab of Dr. Sven Enerback and have been described previously [19].

*Prrx1^Cre^-Irs1^fl/fl^* (*Irs1^cko^*), *Prrx1^Cre^-Irs2^fl/fl^* (*Irs2^cko^*) and the double *Prrx1^Cre^-Irs1^fl/fl^/Irs2^fl/fl^* (*Irs1/2^cko^*) mice used in this study were produced and maintained in our research colony at MaineHealth Institute for Research (MHIR). Mice were housed in polycarbonate cages on sterilized paper bedding and maintained under 14-hour light, 10-hour dark cycles. Sterilized water and Teklad Irradiated Global 19% Protein Rodent Diet (# 2919, ENVIGO) was available ad libitum. In addition, because of the inability of *Irs1/2^cko^* mice to reach the water bottle or grain hopper due to severely shortened limbs, DietGel 31M (ClearH2O) was also available ad libitum to these mice and their littermate controls. At sacrifice, serum, long bones, and IWAT depots were collected for further analysis. For each experiment, the numbers of mutant and control mice used are provided in results and figure legends. All experimental studies and procedures involving mice were reviewed and approved by the Institutional Animal Care and Use Committee at the MaineHealth Institute for Research.

### 2.2 Genotyping

The presence of *Irs1* and *Irs2* floxed alleles were determined utilizing tail DNA and the Terra PCR Direct Polymerase kit (Clontech, Cat# 639270) and the following primers: IRS1F *5’GCTAATAGTGCCAGGTGTGAGATC3*’ and IRS1R 3’GGACGCGGGTGACCTGCTAG5’ (*WT*= 278bp, *fl*=217bp); IRS2F 5’-ACTTGAAGGAAGCCACAGTCG-3’ and IRS2R 3’-GTCCACTTTCCTGACAAGC-5’ (*WT*= 200bp, *fl*=240bp).

### 2.3 DEXA

Groups of *Irs1^cko^, Irs2^cko^, Irs1/2^cko^* as well as control littermates for each strain were measured at 8 and 16 weeks of age for fat mass, fat-free mass (hereafter reported as lean mass) and areal bone mineral density (aBMD) utilizing the PixiMus dual energy X-ray densitometer (GE-Lunar, Madison, WI, USA) utlizing previously described methods [15]. Additional cohorts of male and female, *Irs1^cko^* and *Irs2^cko^* and corresponding littermate controls were aged and scanned at 1 year of age prior to sacrifice.

### 2.4 Whole Mount Skeletal Staining

To assess gross anatomical skeletal morphology, skeletal whole mounts were prepared from 12-week-old male and female *Irs1^cko^, Irs2^cko^, Irs1/2^cko^* and *WT* controls (n=2/geno/sex/strain) utilizing previously published methods [24]. Briefly, mice were sacrificed, then, skin, eyes, adipose and visceral organs were removed. Specimens were then dehydrated and fixed over a period of days through a series of ethanol and acetone solutions prior to being stained with Alcian Blue. Specimens were then washed with ethanol and subjected to a KOH Alizarin Red stain. Finally, specimens were cleared with a KOH solution and stored in glycerol until imaging.

### 2.5 Insulin and Glucose Tolerance Tests

Female and male *Irs1^cko^, Irs2^cko^*, *Irs1/2^cko^* and respective *WT* mice were tested at 16 weeks of age for glucose and insulin tolerance. Additionally, a second aged cohort of *Irs1^cko^, Irs2^cko^* and *WT* controls were retested at 8 months of age. For the glucose tolerance test, mice were placed in a clean cage with water and fasted for 6 hrs prior to a 1g/kg dose IP injection of glucose. Blood glucose levels were measured at 0, 15, 30, 45, 60 and 120 min post injection using the AlphaTRAK 2 Blood Glucose Monitoring System Kit (Zoetis, New Jersey) per the manufacturer’s instructions. For the insulin tolerance test, mice were fed *ad libitium* and injected I.P with insulin (1U/kg) and blood glucose levels measured as above.

### 2.6 μCT Methods

A high-resolution desktop micro-tomographic imaging system (μCT40, Scanco Medical AG, Brüttisellen, Switzerland) was used to assess trabecular and cortical bone architecture in the distal femoral metaphysis and mid-diaphysis, respectively. Scans were acquired using a 10 μm^3^ isotropic voxel size, 70 kVP, 114 μA, 200 ms integration time, and were subjected to Gaussian filtration and segmentation. Image acquisition and analysis protocols adhered to guidelines for the assessment of rodent bones using μCT [25].

In the femur, trabecular and cortical bone microarchitecture was evaluated utilizing previously described methods [26]. Due to varying sizes of bone the trabecular bone microarchitecture was evaluated in a region beginning 1.3% of the total femur length superior to the distal growth plate and extending proximally 10% of the femur length. The lengths of the trabecular regions of interest ranged from 1,210 μm for the shortest femur to 1,590 μm for the longest femur. The trabecular bone regions were identified by then manually contouring the endocortical region of the bone.

### 2.7 Histology

All limbs for histological analysis were isolated, fixed in 4% PFA overnight in the cold room with gentle shaking and then decalcified for 7 days in 14% EDTA followed by processing and embedding in paraffin. Tissue sections were cut (5 μm), collected on slides and then processed as described below either by the MHIR Histotology Core or UNE Center for Pain Research Histology and Imaging Core (RRID: SCR_017885).

#### 2.7.1 Saffron O staining

18.5 dpc hindlimbs of *Irs^cko^* mutant and control pups were processed as described above and then stained for Saffranin O and counterstained with fastgreen utilizing standard histological procedures.

#### 2.7.2 Newborn RNASCOPE

For in situ mRNA hybridization, *Irs^cko^* mutants and *WT* littermate control newborn hind limbs were processed as described above and then analyzed using the RNAscope 2.5 High Definition (HD) RED assay kit (Advanced Cell Diagnostics, Inc., Hayward, CA, catlog # 322360) according to the manufacturer’s instructions. Probes for *Col1a1* (# 319371), *Col2* (# 407221), *Col101a1* (# 426181) *Sox9* (# 401051) were custom ordered from ACD.

#### 2.7.3 TUNEL Staining

Limbs from 12-week-old *Irs1/2^cko^* and *WT* mice were processed as above and Hematoxylin and Eosin staining was performed to study the growth plates (n=3/genotype). TUNEL staining was then performed using previously published methods [27].

### 2.8 Metabolic cage analysis

Indirect calorimetry measurements were performed using the Promethion Metabolic Cage System (Sable Systems) located in the Physiology Core Department of MHIR (RRID:SCR_029137). Data acquisition and instrument control were performed using the MetaScreen software version 2.2.18, and the obtained raw data were processed using ExpeData version 1.8.2 (Sable Systems) using an analysis script detailing all aspects of data transformation. Mice were subjected to a 14-hour light, 10-hour dark cycle during the study, which consisted of a 12-hour acclimation period followed by a 72-hour sampling duration. Data shown are representative of the 24-hour average of this period. Detailed cage setup, gas measurement equipment, indirect calorimetry calculations and activity measurements have been described previously [28]. ANCOVA analysis was performed between energy expenditure (EE), lean, fat, and total body mass to determine whether these variables could explain the noted changes in EE. No significant covariation was found between EE and any of the body composition variables thus EE, is reported in Kcal/hr.

### 2.9 Metabolomics

Metabolites in the serum from 16-week-old *Irs1/2^cko^* and *WT* mice (n=5/geno/sex) were measured at the Stable Isotope and Metabolomics Core (SIMC) Facility of the New York Regional Diabetes Center (NYR-DRC) at the Albert Einstein College of Medicine using the Sciex 6500+ QTRAP with Acquity UPLC. Module 14 was utilized for analysis, which will semi-quantify up to 500 metabolites. Briefly, 30 μl of each sample was added to 120 μl of methanol with internal standards. After vortexing, the samples were centrifuged at 14000rpm for 10 min and the supernatants were transferred into glass vials for injection. The samples were then analyzed with Ace PFP columns on the AB Sciex 6500+ QTRAP. A pooled quality control (QC) sample was injected six times for the coefficient of variation (CV) calculation for data quality control. The data set was imported into SIMCA-p software for multivariate analysis and a supervised PLS-DA was performed. No valid model was established between the 4 groups. A 2 group PLS-DA model was established, which indicates that genotype, not sex, is the dominant source of variation (see **Fig. S4A**). The variable importance in the projection (VIP) values for the first component of the PLS-DA model are listed in the result file. The metabolites with VIP scores of 1 were identified and used to find the enrichment pathways of male and female *Irs1/2^cko^* metabolites versus *WT* controls. A total of 71 metabolites from both males and females of all the 203 detected were submitted to Metaboanalyst 5.0 to identify pathways significantly enriched (FDR=0.05)

### 2.10 Serum IGF-1 and insulin measurements

Serum IGF-I and insulin levels were measured by ELISA (ALPCO, # 22-IG1MS-E01 and Crystal Chem, # 90080) per manufacturer’s instructions. The sensitivities of the assays were 0.315 ng/ ml for IGF-I and 0.15 ng/ml for insulin. The intra/inter-assay variation for the assays was <10%. All samples were analyzed within the same assay.

### 2.11 Single cell RNAseq analysis

Publicly available single-cell RNA-sequencing (scRNA-seq) data was analyzed from young (8–10 wks) and old (10 months) male and female mice, published previously [29] (GEO accession: GSE249528). Processed count matrices for periosteal stromal cells (PSC) were downloaded from GEO; these included periosteal cells and bone marrow–derived stromal populations. Cells expressing fewer than 300 or more than 7,000 genes or with >10% mitochondrial reads were excluded, resulting in 7,321 high-quality cells for downstream analysis. Quality control, normalization, clustering, and visualization were performed using Seurat (v4). Dimensionality reduction was conducted by principal component analysis (PCA), and the first 15 principal components, as determined by the elbow plot, were used for clustering. Graph-based clustering was performed at a resolution of 0.2, and results were visualized using Uniform Manifold Approximation and Projection (UMAP). Clusters were annotated based on the expression of marker genes described by Liu et al., identifying Dpt+Cd34+ FL-PCs, Postn+ CL-PCs, and canonical lineage specific markers for immune, fibroblast, endothelial, chondrocyte and other cell populations.

### 2.12 Statistical analysis

All data are expressed as the mean ± SEM. Results were analyzed for statistically significant differences utilizing a Student’s t-test with Prism version 10.1.1 statistical software (GraphPad Software Inc). Additional ANCOVA analyses between energy expenditure and body composition parameters were performed with JMP statistical software version 17.2 (JMP Statistical Discovery LLC). Statistical significance was set at p < 0.05.

## 3 Results

### 3.1 Description of *Irs^cko^* mutants at birth and body composition at 8wks of age

At birth no discernable differences were noted in *Irs1^cko^* or *Irs2^cko^* mutant mice compared to their *WT* littermate controls. *Irs1/2^cko^* mutant mice however, were easily detected by their severely shortened limbs. At wean *Irs1/2^cko^* mice continued to be easily discerned by their smaller size and “seal-like waddle” gait. *Irs1^cko^* mice could be detected in general by their smaller limb size whereas no noticeable differences were noted between *Irs2^cko^* mutants and controls.

At 8 weeks of age both sexes of the *Irs1^cko^* and the more severely affected *Irs1/2^cko^* mice weighed significantly less than *WT* controls. However, no differences in body weight were noted between *Irs2^cko^* mice and controls **(Fig. 1A&B)**. DEXA analysis revealed that both *Irs1^cko^* and *Irs1/2^cko^* mice had significant reductions in lean and fat mass **(Fig. 1C-F)** resulting in the decreased body weights noted. Analysis of the midshaft of the femur revealed that both *Irs1^cko^* and *Irs1/2^cko^* mutant mice had highly significant reductions in femoral aBMD (m & f, mutant vs *WT*; p<0.0001) relative to controls. Whereas no differences were noted in femoral aBMD in the *Irs2^cko^* male and female mice **(Fig. 1G&H)**.

**Figure 1.**
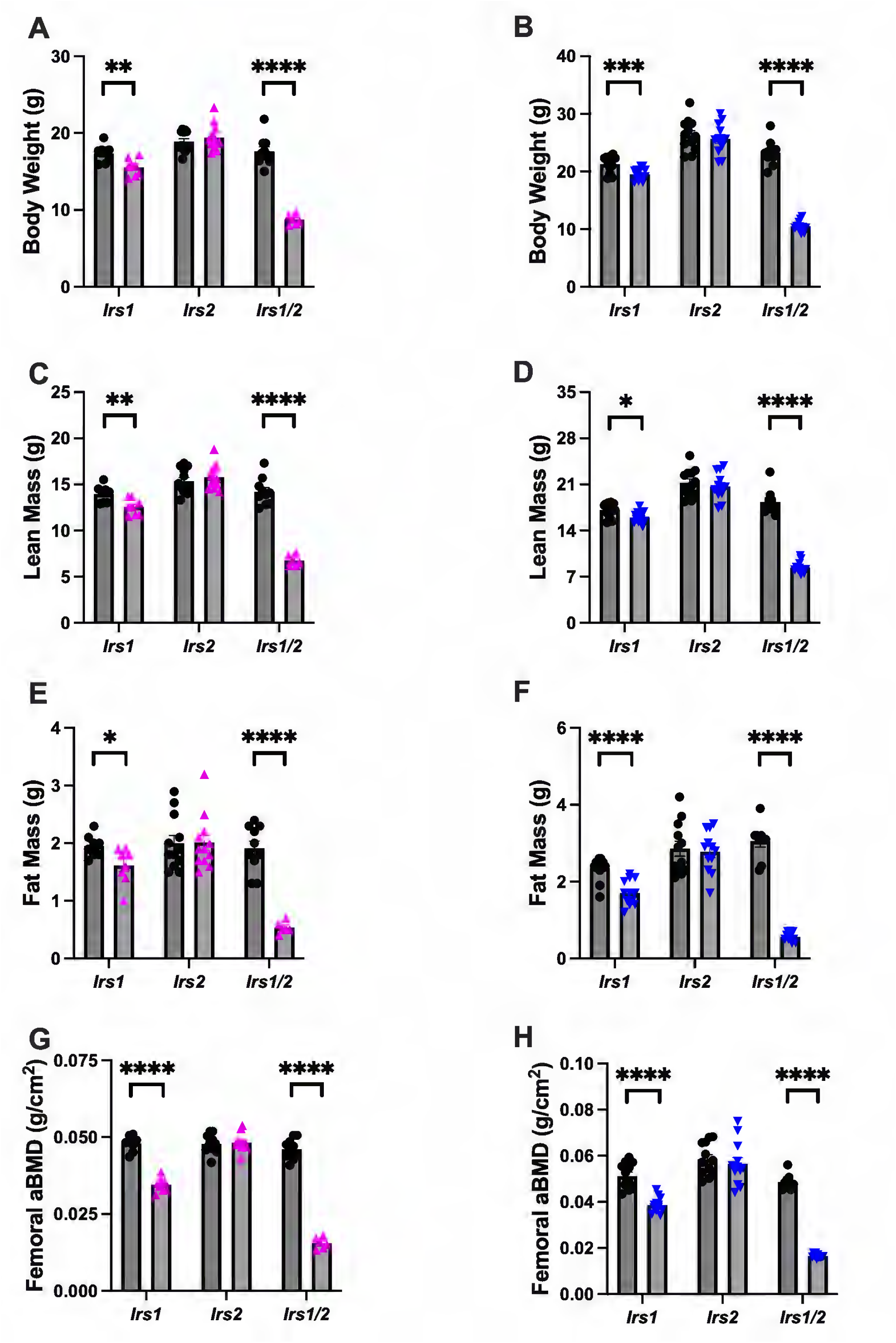
Body composition at 8 weeks of age. Body composition measured by DEXA scanning in *Irs1^cko^*, *Irs2^cko^* and *Irs1/2^cko^* female (pink) and male (blue) mutant and littermate control mice showed significant reductions in body weight (**A&B**), lean mass (**C&D**), fat mass (**E&F**) and femoral aBMD (**G&H**) in *Irs1^cko^* and *Irs1/2^cko^* mice, while *Irs2^cko^* mice were unaffected. n=6-12/sex/geno/strain; *, *p* < 0.05; **, *p* < 0.01; ***, *p* <0.0001; ****, *p* < 0.0001.

### 3.2 Irs1 and Irs2 affect endochondral ossification during skeletal development

To determine if there were any gross anatomical differences in skeletal morphology whole mount skeletal preps were prepared from male and female *Irs* mutant mice and their respective controls **(Fig. 2)**. *Irs1^cko^* whole mount preps revealed significantly shorter as well as smaller periosteal circumferences of the long bones compared to *WT* controls **(Fig. 2A)**. However, cartilage (blue) and bone (red) staining patterns appeared similar between mutant and controls. No differences were noted between *Irs2^cko^* and *WT* control mice **(Fig. 2B)**. *Irs1/2^cko^* whole mounts revealed a normal axial skeleton with severely affected long bones. Upon closer inspection it was noted that *Irs1/2^cko^* mutant long bones in addition to having significantly reduced length and circumference appeared to be incompletely developed at the proximal and distal ends, evidenced by misshapen distal epiphyses and blue staining indicative of cartilage compared to controls **(Fig. 2C)**.

**Figure 2.**
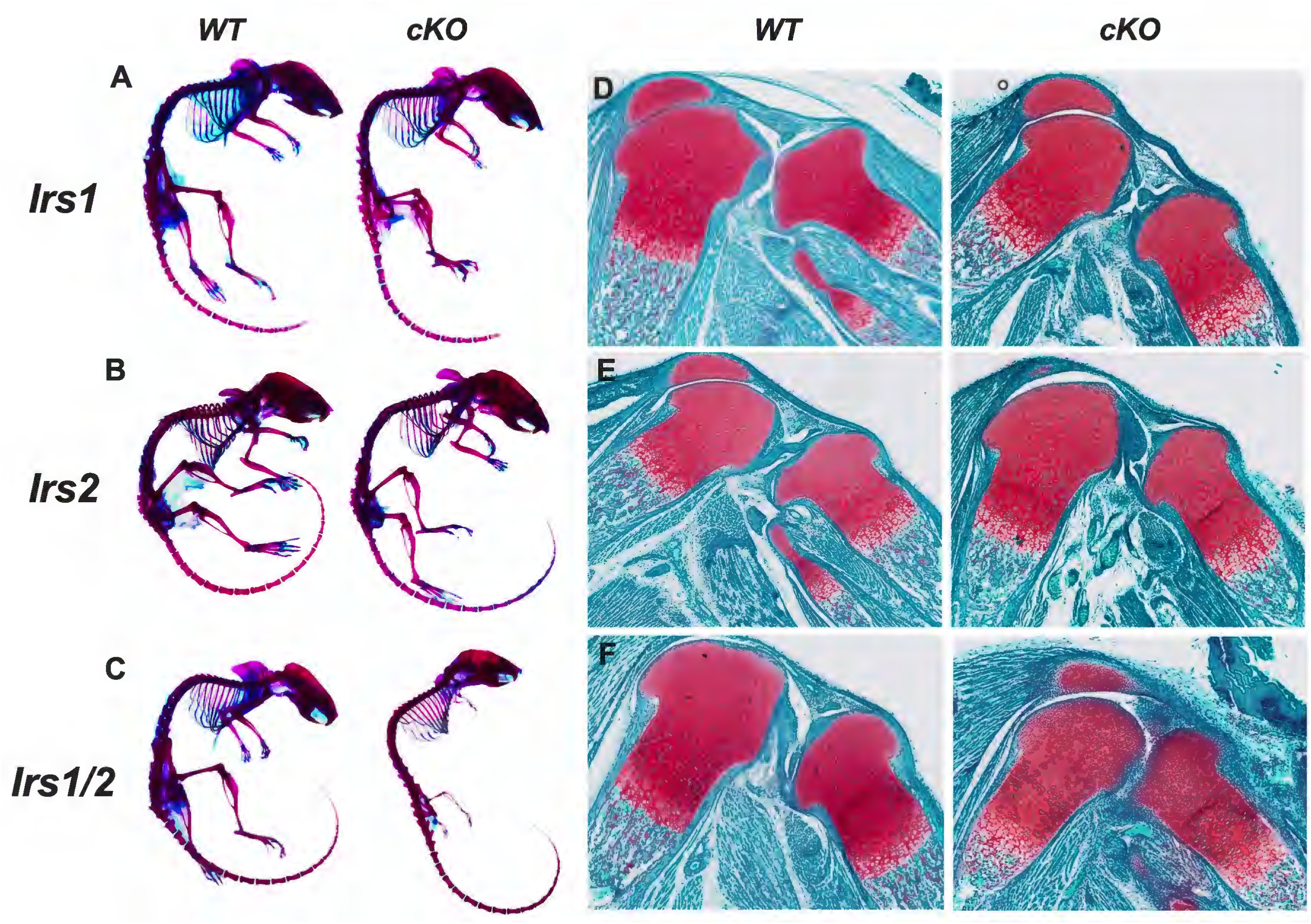
Whole mount skeletal staining. Skeletal preparations from 12-week-old *Irs* mutant mice and controls stained with Alizarin red (bone) and Alcian blue (cartilage). Staining revealed shorten long bones in *Irs1^cko^* males (**A**), while no differences were noted **in** *Irs2^cko^* females (**B**). *Irs1/2^cko^* males had severely shortened long bones that appeared underdeveloped and misshapen compared to controls (**C**). Saffranin O staining of 18.5 dpc hindlimbs of *Irs^cko^* mutants revealed normal morphology (**D,E,F**).

To determine whether the skeletal defects observed in adult *Irs1/2^cko^* mice arise during development, H&E stained sections of 18.5 dpc hindlimbs were examined. Although the overall architecture of the growth plate, including proliferative, columnar, and hypertrophic chondrocyte zones, appeared largely normal, the femurs and tibias of double knockout mice were smaller than those of littermate controls **(Fig. 2D-F))**. By 12 weeks of age, histological analysis revealed a severely underdeveloped growth plate and complete absence of the secondary ossification center in mutant femurs, with enlarged cells occupying this region **(Fig. S1A)**. TUNEL staining demonstrated increased apoptosis in the secondary ossification region of mutant bones, suggesting impaired cell survival is contributing to the developmental defects **(Fig. S1B)**. RNAscope analysis of newborn long bones showed that expression of *Col1a1* and *Col2a1* was comparable between genotypes, whereas expression of the hypertrophic chondrocyte marker *Col10a1* and the chondrogenic transcription factor *Sox9* was reduced in mutant bones, particularly in the developing secondary ossification region **(Fig. S2B-E)**. These findings indicate that although early growth plate organization is largely preserved, the loss of Irs1/2 signaling impairs chondrocyte maturation and secondary ossification during postnatal skeletal development.

### 3.3 Deletion of *Irs1* and *Irs2* results in decreased BMD, femur length and cortical bone mass

By 16 weeks of age decreased femoral aBMD was noted in all three *Irs^cko^* mutant strains of mice in both sexes **(Fig. 3A&B)**. *Irs1/2^cko^* mice were found to be the most severely affected exhibiting a ∼60% decrease in aBMD (m & f, *Irs1/2^cko^* vs *WT*; n= 6-12 mice, p<0.0001), followed by a ∼20% decrease in *Irs1^cko^* mice (*Irs1^cko^* vs *WT*, m & f; p<0.0001) and a 5% decrease in the least affected *Irs2^cko^* mice (*Irs2^cko^* vs *WT*; m: p=0.04, f: p=0.01). Ex vivo femur lengths revealed shorter femur length in all three mutant strains which followed a similar pattern of severity **(Fig. 3C&D)**. *Irs1/2^cko^* femurs exhibited the shortest length with a 60% decrease relative to controls (*Irs1/2^cko^* vs *WT*, m & f; p<0.0001), then *Irs1^cko^* with a 15% decrease in length (m & f, *Irs1^cko^* vs *WT*; p<0.0001) while *Irs2^cko^* only exhibited a 3% decrease in femur length (*Irs2^cko^* vs *WT*; m: p=0.02, f: p=0.06).

**Figure 3.**
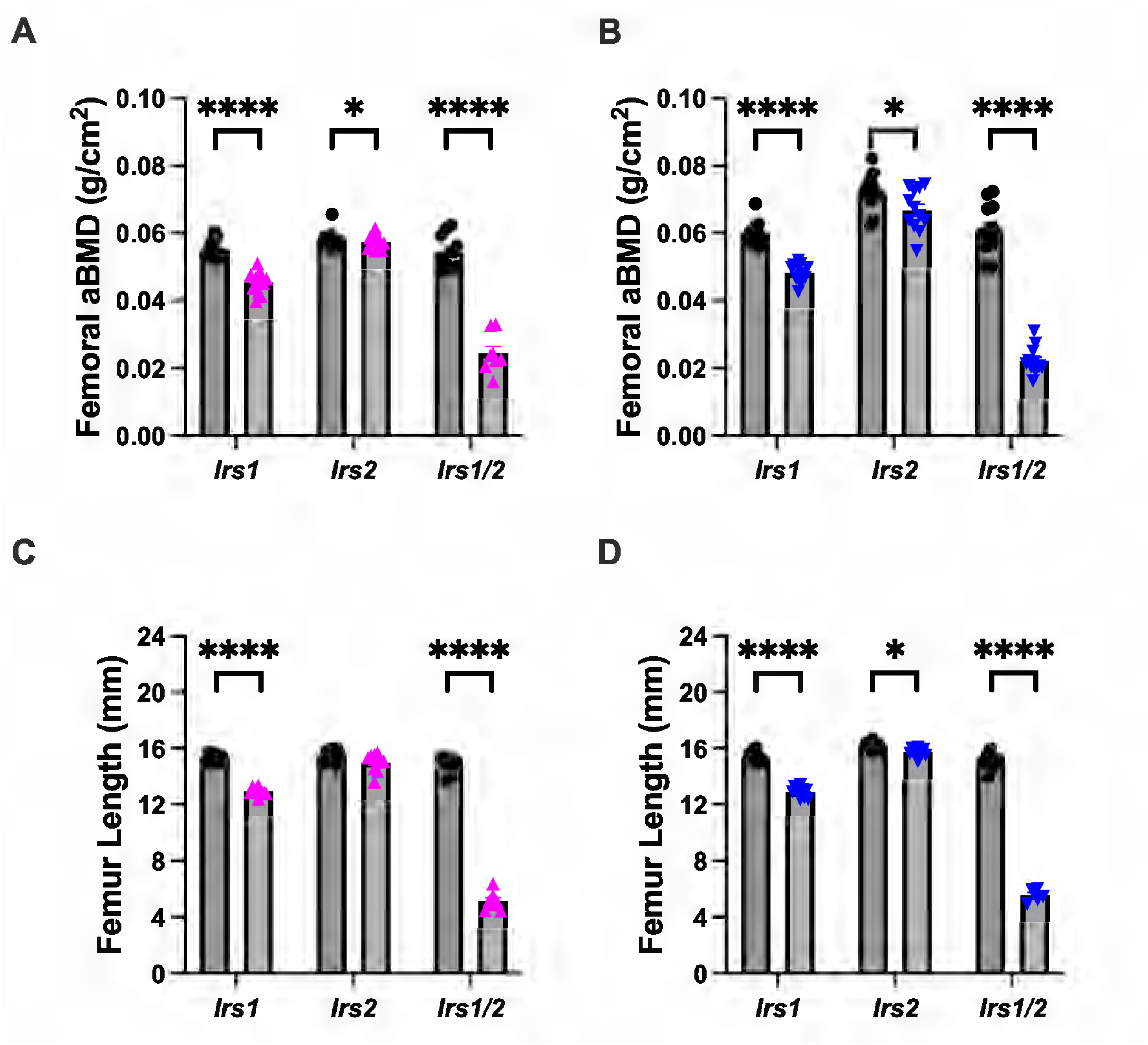
Femoral aBMD and length at 16 weeks of age. DEXA analysis revealed decreased femoral aBMD in female (pink) and male (blue) *Irs1^cko^*, *Irs2^cko^* and *Irs1/2^cko^* mice (**A&B**). Ex vivo femur lengths were also significantly decreased relative to controls (**C&D**) with *Irs1/2^cko^* femurs being the most affected, followed by *Irs1^cko^* and then *Irs2^cko^.* n=6-12/sex/geno/strain; *, *p* < 0.05; **, *p* < 0.01; ***, *p* <0.0001; ****, *p* < 0.0001.

The structural characteristics of *Irs* mutant femurs were then determined by μCT **(Table 1).** Evaluation of trabecular bone in the distal region of male *Irs1^cko^* femurs revealed significant increases in connectivity density (Conn.D.) and trabecular number (Tb. N) while trabecular thickness (Tb. Th) and overall trabecular bone volume /total volume (BV/TV) were unchanged. Female *Irs1^cko^* trabecular bone was not different from controls other than a slight but significant decrease in Tb. Th. No differences in any trabecular parameters were noted between male and female *Irs2^cko^* and *WT* femurs **(Table 1)**. Due to the lack of a well-defined organized growth plate in the *Irs1/2^cko^* long bones **(Fig. S2A; 4A&C)**, reliable trabecular parameters were not attained in this study.

Analysis of cortical bone at the midshaft of the femur confirmed the decreased aBMD noted above as cortical tissue mineral density (Ct. TMD) in the *Irs1^cko^*and the *Irs1/2^cko^* mutant femurs was significantly reduced. However, no significant differences were noted in *Irs2^cko^* male femurs vs. *WT* controls while female *Irs2^cko^* femurs showed significantly increased Ct. TMD relative to *WT*. *Irs1^cko^* male and female femurs had reductions in cortical bone area fraction (Ct.Ar/Tt.Ar), medullary area (Ma.Ar), cortical thickness (Ct. Th.) and overall smaller periosteal circumferences. While *Irs2^cko^* female femurs exhibited significant decreases in cortical area (Ct.Ar), total area (Tt.Ar) as well as Ma.Ar, the overall Ct.Ar/Tt.Ar and Ct. Th. was not changed. In contrast, male *Irs2^cko^* femurs had slight but significant reductions in Ct.Ar/Tt.Ar and Ct. Th. Analysis of the *Irs1/2^cko^* femurs revealed severely reduced Ct.Ar, Ma.Ar, Ct. Th and periosteal circumferences **(Table 1.; Fig. 4B&D)**.

**Figure 4.**
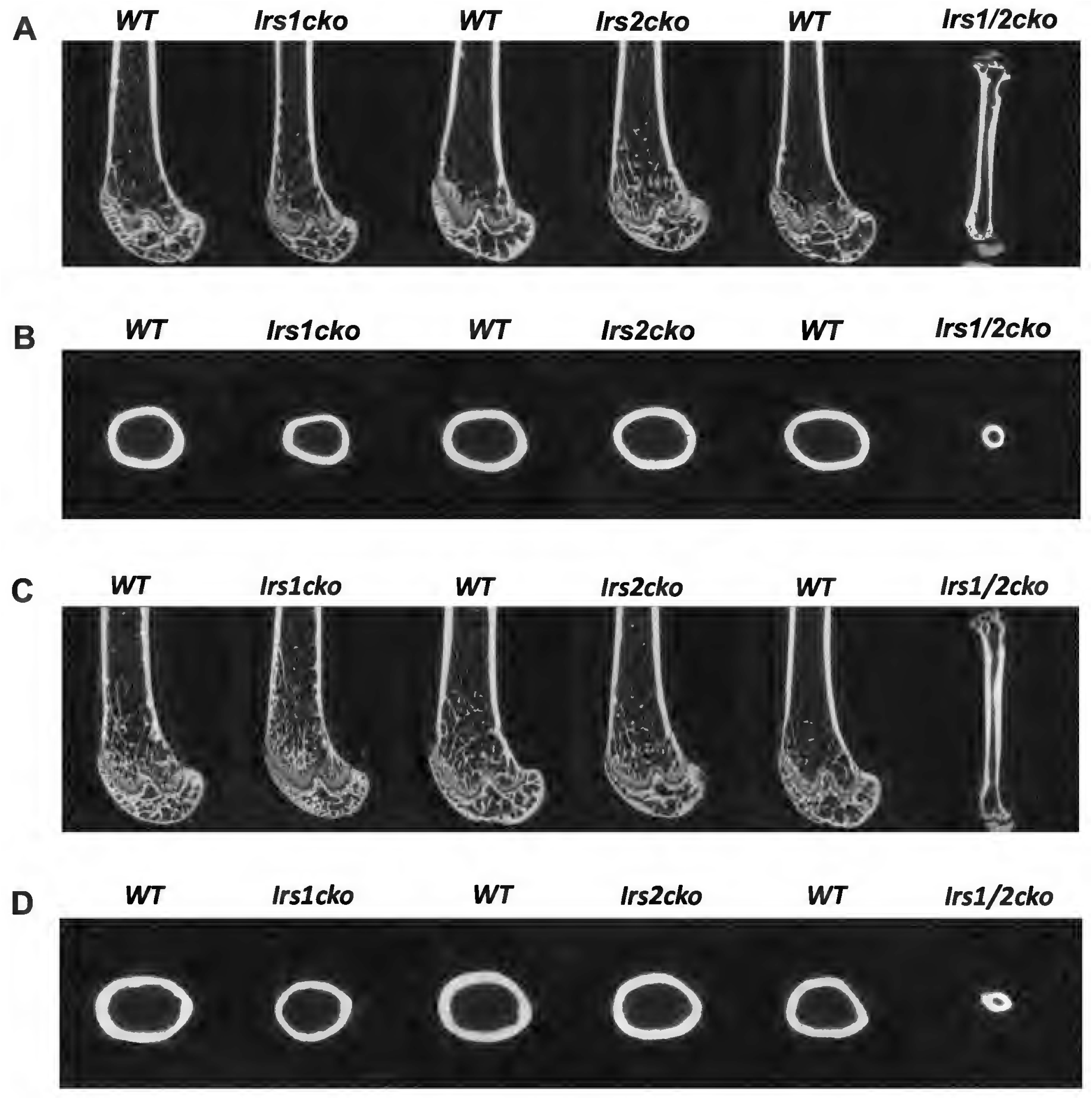
Distal trabecular and cortical midshaft images of 16 week old femurs. Representative images from µCT analysis of *Irs1^cko^*, *Irs2^cko^* and *Irs1/2^cko^* female (**A&B**) and male (**C&D**) mutant femurs and their respective controls. Trabecular bone mass (**A&C**) was unaffected by the conditional deletion of *Irs1* or *Irs2*, while the double knockouts could not be properly analyzed due to the lack of a well-defined growth plate. However, reductions in cortical bone mass were noted (**B&D**) with *Irs1/2^cko^* femurs being the most affected, followed by *Irs1^cko^* and then *Irs2^cko^.* n=6/sex/geno/strain; *, *p* < 0.05; **, *p* < 0.01; ***, *p* <0.0001; ****, *p* < 0.0001.

### 3.4 Effects of *Irs1* and *Irs2* deletion on body composition and glucose homeostasis at 16 wks of age

Mutant *Irs1^cko^* mice continued to have reduced body weight relative to controls at 16wks of age **(Fig. 5A&B)**; *Irs1^cko^* vs *WT*; m: p<0.0001, f: p=0.003), while no discernable differences were noted in *Irs2^cko^* mutant mice of either gender. The double ko *Irs1/2^cko^* mice continued to weigh ∼ 50% of their littermate controls (*Irs1/2^cko^* vs *WT*, m & f; p<0.0001). Significant reductions in lean and fat mass as measured by DEXA were noted in both genders of *Irs1^cko^* and *Irs1/2^cko^* 16-week-old mice **(Fig. 5C-F)**. Ex vivo isolated inguinal white adipose tissue (IWAT) depots from *Irs1^cko^* mutants weighed significantly less than controls (*Irs1^cko^* vs *WT*, m & f; p<0.0001). While *Irs2^cko^* IWAT weights were unchanged compared to controls. *Irs1/2^cko^* IWAT depots were the most affected of the three (**Fig. 5G&H**; *Irs1/2^cko^* vs *WT*, m & f; p<0.0001) with a string like appearance compared to the fully formed depot of the controls.

**Figure 5.**
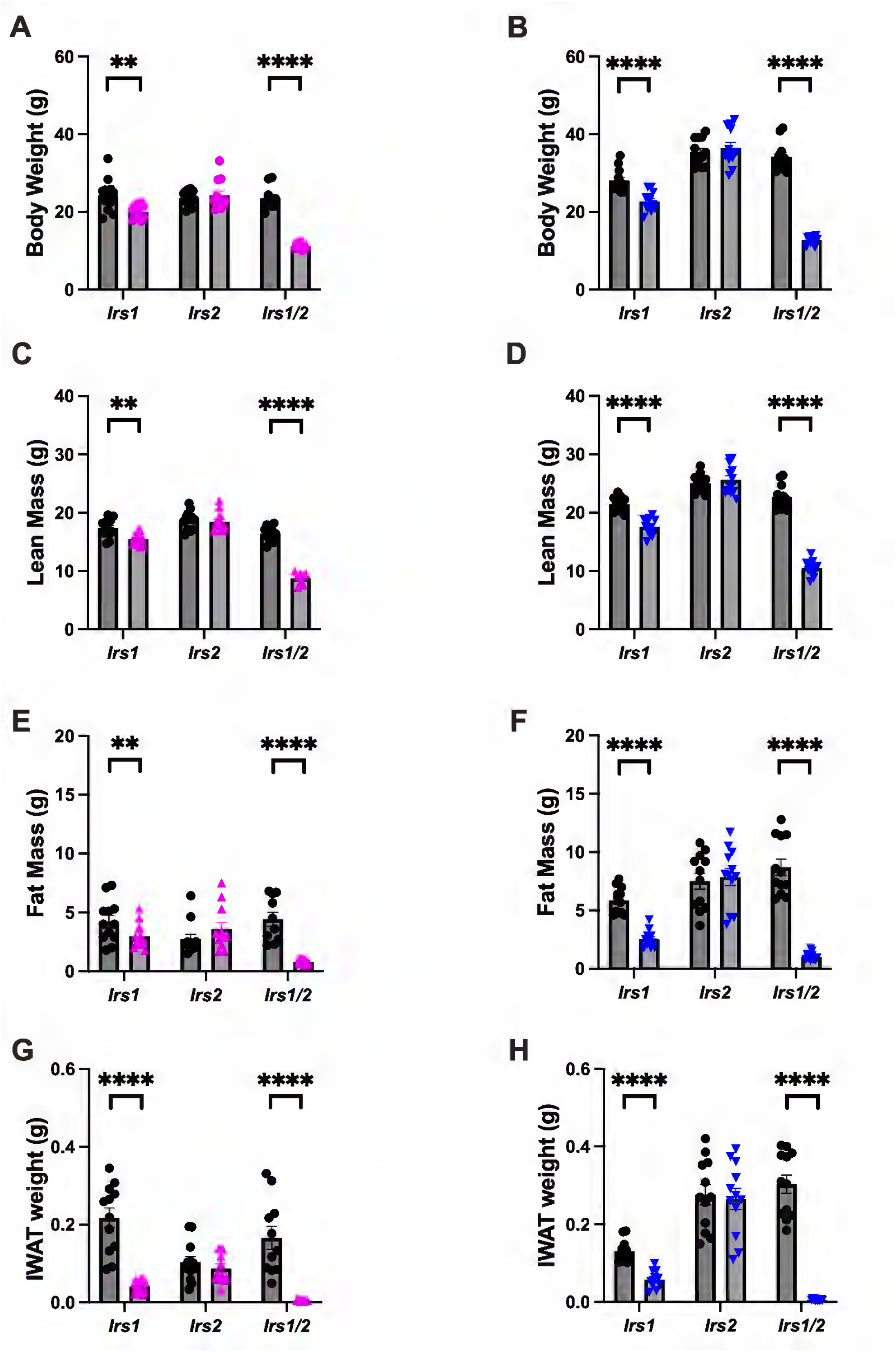
Body composition at 16 weeks of age. Body composition measured by DEXA scanning in *Irs1^cko^*, *Irs2^cko^* and *Irs1/2^cko^* female (pink) and male (blue) mutant and littermate control mice prior to sacrifice. As noted at 8 weeks of age *Irs1^cko^* and *Irs1/2^cko^* mice had significant reductions in body weight (**A&B**) due to less lean (**C&D**) and fat mass (**E&F**) while *Irs2^cko^* mice were unaffected. Ex vivo inguinal white adipose tissue (iWAT) weights (**G&H**) followed similar patterns noted above. n=6-12/sex/geno /strain; *, *p* < 0.05; **, *p* < 0.01; ***, *p* <0.0001; ****, *p* < 0.0001.

Due to these changes in body composition and IRS’s known roles in glucose homeostasis, glucose and insulin tolerance tests (GTT/ITT) were performed prior to sacrifice. No significant differences were noted in GTT’s between *Irs1^cko^* and *Irs2^cko^* mutant mice and their respective controls at 16 weeks of age. *Irs1/2^cko^* mutant mice however exhibited trends of improved glucose tolerance relative to controls **(Fig. S3 A&B)**. No significant differences were noted in ITT’s between *Irs1^cko^, Irs2^cko^* or *Irs1/2^cko^* mutant and control mice at 16 weeks of age **(Fig. S3C&D)**.

### 3.5 Effects of *Irs1* and *Irs2* deletion on glucose and energy metabolism in aging mice

To test the effects of *Irs1* and *Irs2* conditional deletion on metabolism with age, mutant mice along with their respective controls were then aged to one year. *Irs1/2^cko^* mice were not aged beyond 16 weeks of age due to their severely shortened and frail limbs. At 8 months of age *Irs1^cko^* and *Irs2^cko^* male mice and controls were again subjected to GTT and ITT’s. Interestingly, *Irs1^cko^* males exhibited improved glucose tolerance compared to controls **(Fig. 6A)**, yet when challenged with insulin exhibited decreased insulin sensitivity **(Fig. 6B)**. No significant differences were noted in the *Irs2^cko^* mice in either the GTT or ITT **(Fig. 6C&D)**. Serum analysis of insulin and IGF-1 post sacrifice at one year of age revealed a significant compensatory increase in circulating insulin levels in the *Irs1^cko^* mice, while no changes were observed in *Irs2^cko^* serum. No changes in IGF-1 levels were noted in either strain. *Irs1/2^cko^* serum on the other hand exhibited a significant decrease in insulin and IGF-1 levels (**Fig. 6E&F**).

**Figure 6.**
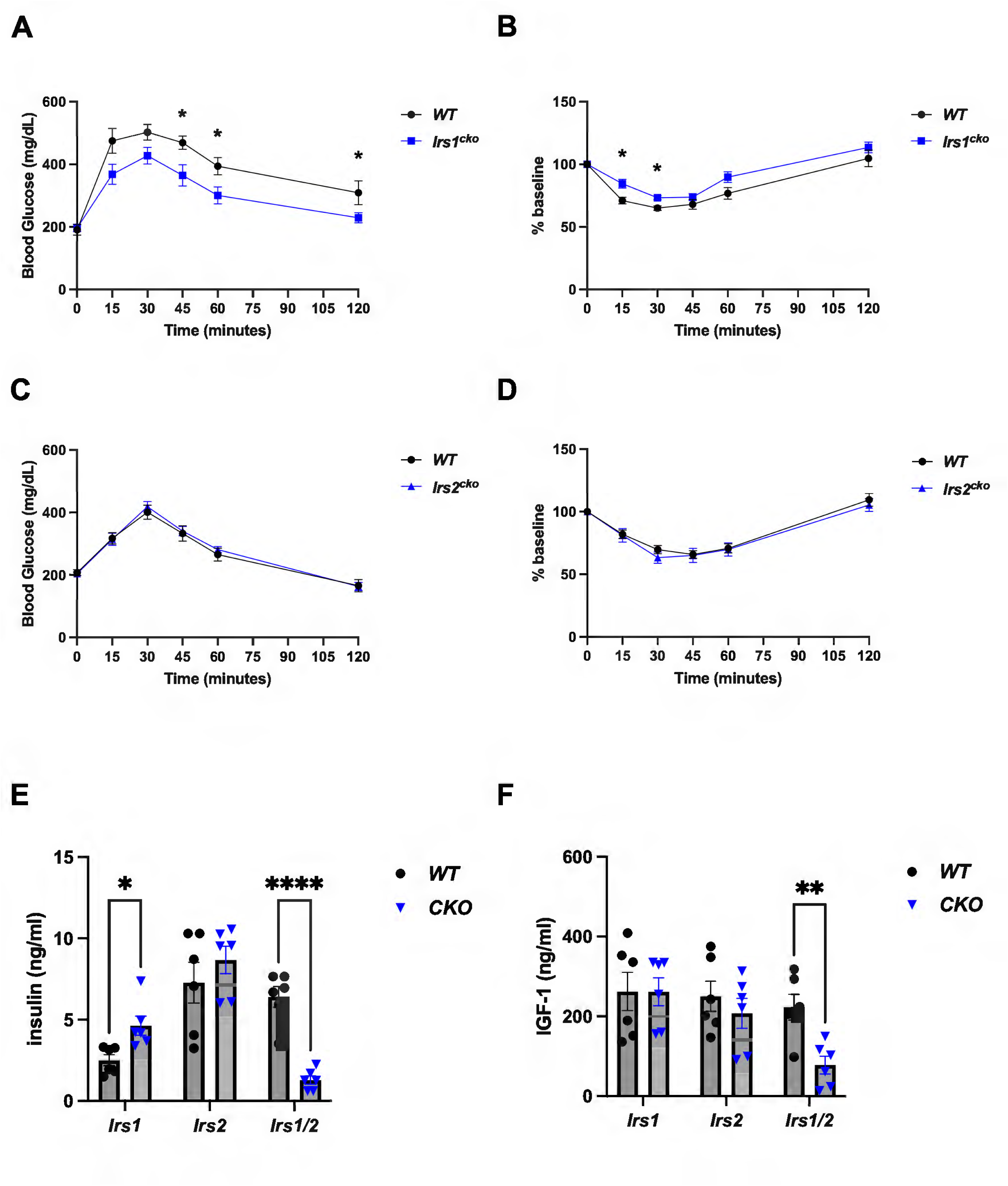
Glucose and insulin tolerance in 8-month-old *Irs1^cko^* and *Irs2^cko^* male mice. Aged *Irs1^cko^* male mice exhibited increased glucose tolerance (**A**) yet reduced insulin sensitivity (**B**) relative to controls, while no differences were noted in *Irs2^cko^* mice (**C&D**). Circulating levels of insulin in 1 year *Irs1^cko^* mice were significantly elevated compared to wildtype, while no significant differences were noted in *Irs2^cko^* serum. In 16 week *Irs1/2^cko^* serum significantly reduced levels of insulin compared to controls were noted **(E)**. Circulating IGF-1 levels show no significant differences in the 1 year old single knockouts but a significant decrease when both *Irs1* and *Irs2* are deleted at 16 weeks of age **(F)**. n=6-8/sex/geno/strain; *, *p* < 0.05; **, *p* < 0.01; ***, *p* <0.0001; ****, *p* < 0.0001.

To further evaluate the effects of deletion on whole body metabolism of *Irs1* and *Irs2* conditionally with age, *Irs1^cko^* and *Irs2^cko^* male mice were then subjected to metabolic cage analysis **(Table 2.)**. *Irs1^cko^* male mice exhibited significant decreases in average total energy expenditure (EE) relative to controls. Analysis of resting EE (REE) revealed no significant differences in the *Irs1^cko^* male mice. However, EE at times of peak activity (AEE) was found to be significantly reduced relative to controls. Yet, analysis of activity patterns revealed significant increases in ambulatory activity and speed within the cage in the *Irs1^cko^* male mice relative to controls. No significant differences were noted in EE or activity patterns with *Irs2^cko^* male mice. Prior to sacrifice at 1 year of age body composition and aBMD of *Irs1^cko^* and *Irs2^cko^* male and female mice were analyzed by DEXA. *Irs1^cko^* mice continued to exhibit significant decreases in body weight due to decreased lean and fat mass, with reduced femoral aBMD **(Fig. 7A-J)**. Conditional deletion of *Irs2* on the other hand had no significant effects on body composition with age. Male *Irs2^cko^* mice exhibited slight but significant reductions in femoral aBMD while no differences were noted in females similar to the patterns observed at 16 wks of age.

**Figure 7.**
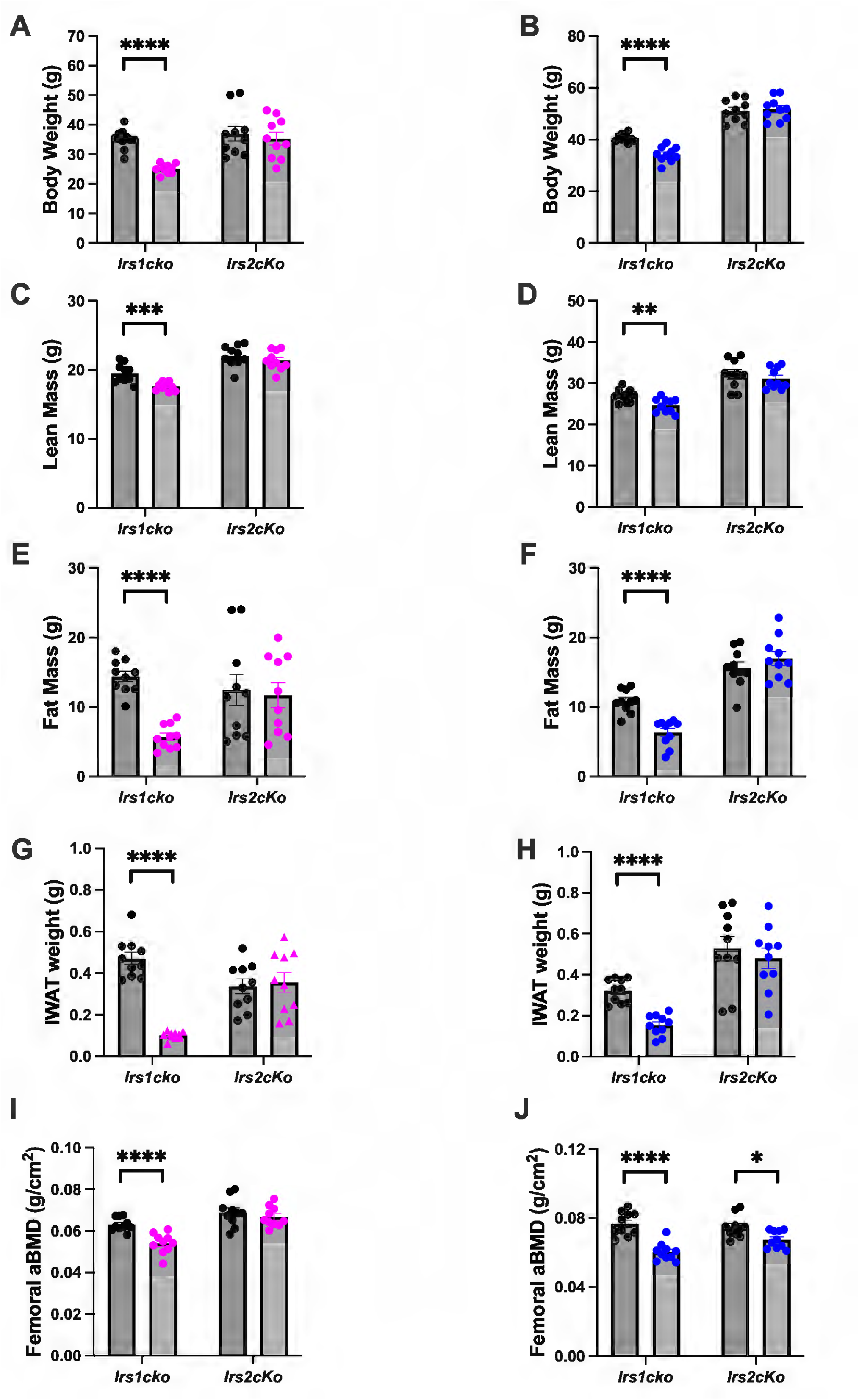
Body composition at 1 year of age. *Irs1^cko^* female (pink) and male (blue) mutant mice exhibited reduced body weight (**A&B**) up to one year of age due to reductions in both lean (**C&D**) and fat mass (**E&F**) while no while no differences were noted in *Irs2^cko^* mice. Ex vivo iWAT weights (**G&H**) followed a similar pattern of significance. Femoral aBMD was significantly reduced in male and female *Irs1^cko^* mice, as well as *Irs2^cko^* males at one year of age (**I&J**). n=10/sex/geno/strain; *, *p* < 0.05; **, *p* < 0.01; ***, *p* <0.0001; ****, *p* < 0.0001.

### 3.6 Serum metabolite analysis in *Irs1/2^cko^* mice at 16 weeks of age

To further investigate the effects of *Prrx1^Cre^* mediated deletion of *Irs1/2* on whole body metabolism, serum metabolite levels from 16-week-old *WT* and *Irs1/2^cko^* male and females (n=5/sex/geno) were measured. Mass spectrometry analysis revealed that the supervised clusters (PLS-DA) for all the *WT* and *Irs1/2^cko^* samples showed a reasonable clustering, with the parameters for PLS-DA of R^2^Xcum=0.282, R^2^Ycum=0.989, Q^2^cum=0.569 **(Fig. S4A)**. this indicates that the two PLS-DA axis component carry 28.2% of the variation across the 203 metabolites measured, R2Y is 0.99, meaning the model fits genotype perfectly using only 28% of the X variation, and the cross validated fit (Q2) is moderately high. Metaboanalyst 5.0 was then utilized to identify five significantly affected pathways (FDR <0.05) that had numerous hits **(Fig. S4B, Table 3A)**. The pathways affected were predominantly from amino acid metabolism, including amino acyl t-RNA biosynthesis, arginine metabolism, alanine/aspartate/glutamate metabolism, cysteine/methionine metabolism and glycine/serine/threonine metabolism pathways. As these pathways share amino acids and metabolites, these metabolites were then further analyzed to identify the individual amino acids that were driving these changes. Amino acids and amino acid-derived metabolites with a VIP score of ≥1 (n = 27) were then compared between genotypes within each sex **(Table 3B)**. Most were lower in *Irs1/2^cko^* serum (23 of 27 in males and 20 of 27 in females), and 24 of 27 changed in the same direction in both sexes. At an unadjusted p < 0.05, nine differed in males (lower: betaine, 3-methylhistidine, 4-aminobutyrate, threonine/homoserine, aspartic acid, N-acetylaspartic acid, glutamic acid and 3-indolepropionic acid; higher: xanthurenic acid) and four in females (lower: creatinine, 5-aminolevulinic acid and lysine; higher: hydroxytryptophol). No metabolite reached p < 0.05 in both sexes.

### 3.7 Differential expression patterns of *Prrx1*, insulin and Igf1 signaling in bone cells

To identify cell populations in bone expressing *Prrx1*, *Irs1*, *Irs2*, *Igf1*, *Igf1r* and *Insr*, a publicly available scRNA-Seq dataset from young and aged mice, [29] was analyzed. The analysis identified 12 transcriptionally distinct cell populations, including fibrous layer periosteal cells (FL-PC), cambium-layer periosteal cells (CL-PC), fibroblasts, vascular smooth muscle cells, endothelial cells, chondrocytes as well as immune cell populations **(Fig. S5)**. *Prrx1* expression was primarily detected in periosteal and stromal populations including FL-PCs and CL-PCs. *Irs1* expression was largely restricted to CL-PCs, whereas *Irs2* was detected in FL-PCs, chondroprogenitors, immune cells and fibroblasts. *Igf1* expression was confined mainly to CL-PCs and FL-PCs, while *Igf1r* was broadly expressed across cell types. On the other hand, *Insr* expression was only noted in the endothelial cells in this dataset. Cell populations expressing *Prrx1* also expressed *Irs1* and/or *Irs2*, as well as *Igf1* and/or *Igf1r* **(Fig. S5)**. This overlap suggests that IGF1 signaling in *Prrx1*+ cells contributes to cortical bone maintenance, consistent with the cortical bone phenotype observed after conditional deletion of *Irs1* and *Irs2* from *Prrx1* expressing cells.

### 3.8 Analysis of *Foxk2^-/-^* mutant bones at 16wks of age

The structural characteristics of *Foxk2*^-/-^ femurs of both sexes and controls were then determined by μCT. By 16 weeks of age decreased length was noted in female *Foxk2^-/-^ femurs,* while no changes were noted in males. Analysis of the trabecular region revealed no significant changes in any of the trabecular bone parameters in *Foxk2^-/-^* femurs **(Table 4.)**. Analysis of cortical bone in male *Foxk2^-/-^* femurs revealed no significant changes in cortical bone other than a reduction in Ma.Ar. However, similar to the female *Irs2^cko^* femurs, female *Foxk2^-/-^* femurs had increased Ct. BMD coupled with decreases in Ma.Ar and Ct. Th.. The moment of inertia and Imax were significantly lower in both the males and females *Foxk2^-/-^* femurs suggesting the lack of Foxk2 signaling results in weaker bones **(Table 4.)**.

## 4. Discussion

We report for the first time the effects of conditional deletion in osteoprogenitors of both *Irs1* and *Irs2* in bone individually and in combination. These data elucidate the role of Irs1/2 proteins in bone development independent of the effects of global Irs1/2 deletion or compensation. First, as expected based on the skeletal phenotype of the global *Irs1* and *Irs2* KOs [8, 10] we found that Irs1 has a more significant role in bone development and maintenance than Irs2. Secondly, in the absence of Irs1 in osteoprogenitors we found that there is a significant loss of cortical bone mass, which cannot be compensated by the presence of Irs2. Third, in the reciprocal *Irs2^cko^* model there is a slight but significant decrease in the cortical bone mass suggesting that Irs1 might potentially be compensating for the loss of Irs2. Lastly, to eliminate any suspected compensation between the proteins noted above, we have generated the *Irs1/2^cko^* mice that exhibited a 50% decrease in body weight, femur length and cortical bone mass illuminating the importance of Irs1 and Irs2 proteins in bone growth promoting effects of insulin or IGF-1 signaling.

The shorter limbs observed with conditional deletion of *Irs1* and to a lesser extent *Irs2* aligns **(Fig. 2&3)** with previous reports examining the effects of IGF-1 signaling on longitudinal bone growth. IGF-1 signaling in *Osterix* positive progenitor cells has been shown to be integral for proper secondary ossification center formation, growth plate and osteoblast maturation as well as metaphyseal bone formation [6]. Furthermore, IGF-1 signaling through Irs1 is necessary for proper chondrocyte proliferation and differentiation into hypertrophic chondrocytes [30]. *Irs1/2^cko^* newborn long bones are severely compromised in size however exhibit the presence of proliferative, pre-hypertrophic and hypertrophic chondrocytes. Likewise, expression patterns of *Col1* and *2* the major components of cartilage appear normal at birth. However, the expression of *Sox9* the master transcription factor regulating chondrocyte maturation appears to be decreased **(Fig. S2)**. Insulin signaling in *Osterix* positive progenitor cells has also been shown to be important in longitudinal bone growth and cortical bone mass accrual [31]. Therefore, the loss of both Irs1 and Irs2 in progenitor cells impedes both insulin and IGF-1 signaling, resulting in the profound decrease in long bone length observed in *Irs1/2^cko^* mice (**Fig.2-4**).

In addition, *Irs1/2^cko^* femurs lacked a fully developed growth plate and secondary ossification centers **(Fig. S1)**. The importance of thyroid hormone (TH) signaling for the initiation of secondary ossification centers and progression via differentiating chondrocytes has been demonstrated [32]. Furthermore, genetic studies have established that TH controls bone growth at least partially through upregulation of IGF-1signaling [33]. Therefore, the loss of IRS1 and IRS2 could potentially delay the effects of TH in regulating the formation of the secondary ossification center.

The increased apoptosis that is observed in the area of the secondary ossification center **(Fig. S1)** along with the lack of *Col101a* expression in this region of *Irs1/2^cko^* mutant bones **(Fig. S2)** is reminiscent of hypoxia-inducible factor 1 alpha (*Hif1a*) null growth plate chondrocytes which exhibit similar cell death without concomitant hypertrophic differentiation [34]. Transcriptional control of HIF1α has been shown to be downstream of insulin and IGF-1 signaling [35]. Thus, the loss of IRS1 and IRS2 might result in decreased HIF1α levels in the growth plate causing uncontrolled hypoxia like conditions resulting in cell death and lack of the formation of secondary ossification centers. In support of this, we have observed decreased expression of *Bnip3* in newborn *Irs1/2^cko^* long bones (data not shown) which is regulated by HIF1α signaling [36].

Our conditional deletions in limb bud mesenchymal cells reported here illuminate the potential endocrine contribution of these proteins to bone homeostasis through IGF-1and insulin signaling. Interestingly, the *Irs2^cko^* cortical bone phenotype is much less severe than what is reported for the global *Irs2^-/**-**^* **(Fig. 4 & Table 1.)**. This suggests that the whole-body impaired glucose homeostasis noted in both the *Irs1*^-/-^ and the more severely affected *Irs2^-/-^* mice might have affected the bone phenotype. Based on the cortical bone phenotype we utilized a previously published scRNA sequencing data set showing the expression of *Prrx1* in the cells of the perichondrium and cambium layers. We identified expression of *Prrx1* in 4 of 12 clusters of cells and strong coexpression with *Irs1*, *Irs2*, along with *Igf1*, and *Igf1r* **(Fig. S5)**. These data suggest the expression of these factors in the osteoprogenitor cells and proper signaling cascades are necessary for maintaining cortical bone.

The importance of insulin signaling in the osteoblast in maintenance of whole-body glucose homeostasis and energy metabolism has previously been demonstrated [4, 5]. Thus, we examined insulin and glucose tolerance in our *Irs1^cko^* and *Irs2^cko^* mice at 16 weeks of age. Surprisingly, both genders of *Irs1^cko^* and *Irs2^cko^* mutant mice exhibited normal glucose and insulin tolerance relative to controls **(Fig. S3)**. However, in 8-month-old mice *Irs1^cko^* mice, decreased average energy expenditure, improved glucose tolerance coupled with increased circulating insulin levels and decreased insulin sensitivity was observed **(Table 3 & Fig. 6)**. These changes are similar to the compensatory hyperinsulinemia in the *Irs1^sml^* [15] and the global *Irs1*^-/-^ mice [8]. *Irs2^cko^* mice on the other hand continued to exhibit normal glucose homeostasis and energy metabolism suggesting the ability of Irs1 to compensate for the loss of Irs2 signaling in the osteoblast with age. Yet, there was no evidence of decreased insulin sensitivity or compensatory hyperinsulinemia as expected in the *Irs1/2^cko^* mice. In fact, evidence of slightly increased glucose tolerance and insulin sensitivity was noted **(Fig. S3)**. However, these mice also exhibit little to no fat mass **(Fig. 1 & 5)** which may ameliorate any effects of Irs1/2 deletion on insulin signaling in osteoprogenitors and whole-body glucose homeostasis. Furthermore, we were unable to age these mice beyond 16 weeks of age due to their frail severely shorter limbs. Thus, the effect of insulin signaling in the osteoblast with age could not be determined in this model. Similar patterns of reduced lean/fat mass and femoral aBMD were observed in both sexes of *Irs1^cko^* mice while the *Irs2^cko^* mice continued to remain unaffected at 1 year of age (**Fig. 7**).

Studies have shown that metabolomics can identify differences in circulating metabolites in both mouse models and humans with bone diseases [37, 38]. In *Irs1/2^cko^* serum, pathway analysis pointed to amino acid metabolism, with lower amino acids and derivatives driving this signal **(Table 3A & B)**. The changes were not confined to non-essential amino acids: the essential amino acids threonine (males) and lysine (females) were reduced and methionine tended to be lower in males, together with aspartate and glutamate. Lower creatinine and 3-methylhistidine are consistent with the reduced lean mass of these mice **(Fig. 5C-F)**. Because essential amino acids, betaine and the gut-microbial tryptophan metabolite 3-indolepropionic acid are derived from the diet, reduced or altered nutrient absorption cannot be excluded as a contributor to these differences. Circulating insulin and IGF-1 are also reduced in *Irs1/2^cko^* mice **(Fig. 6E&F)**. Low insulin would be expected to raise rather than lower circulating amino acids, thus the reductions in body size, lean mass and differential nutrient intake of these mice are mostly likely contributing to the reduction in amino acids noted in these mice.

Nonetheless, a lower circulating amino acid supply is relevant to the skeletal phenotype. The significance of individual amino acids, like glutamine and proline in the glutamate pathway have recently been determined to support osteoblast function [39–41]. Likewise, lysine, threonine and methionine promote osteoblast proliferation and differentiation, with lysine increasing IGF-1 and nitric oxide production in human osteoblasts [42]. In older adults, serum amino acid profiles are associated with osteoporosis in a sex-specific manner, with lysine among the amino acids linked to lower risk in men [43]. The role of Eif2/AK4/GCN2 an amino acid sensing kinase that is activated under conditions of amino acid deficiency has also been implicated in low bone mass [44]. The decrease in arginine metabolism observed in the *Irs1/2^cko^* serum is also of note as it can control IGF-1 signaling [45].

Tryptophan itself was not reduced in *Irs1/2^cko^* serum, but its metabolites diverged: 3-indolepropionic acid was lower, whereas xanthurenic acid, a product of the kynurenine pathway, was higher in males. Kynurenine inhibits proliferation and osteogenic differentiation of bone marrow mesenchymal stem cells, induces bone loss with increased osteoclast activity and marrow adiposity in mice [46], and is associated with fragility hip fracture and markers of bone resorption in human bone marrow [47]. Whether tryptophan is diverted toward this pathway in *Irs1/2^cko^* mice remains to be tested.

Insulin and IGF-1 signaling pathways in relation to whole body metabolism as well as bone homeostasis have been rigorously investigated and reviewed in the literature. More recently, studies have targeted downstream transcriptional factors that respond to insulin and IGF-1 signaling in skeletal cells. Conditional deletion of forkhead transcription factors family members FoxO1, 3, 4 has demonstrated their importance in bone cell function and intracellular signaling [48]. Furthermore, additional forkhead transcription factors *forkhead*/*winged helix* transcription factors *Foxk1* and *Foxk2* have been shown to be reciprocally regulated to FoxO1 in response to insulin signaling. Evidence suggests a role for these proteins in the control of apoptosis, metabolism, and mitochondria function [19, 20]. Recent work suggests a role for *FoxK1* in osteoblast function [21], while the role for *Foxk2* in bone homeostasis is unknown. Data presented here reveal decreased cortical bone mass in *Foxk2^-/-^* females similar to our *Irs1^cko^* mice. Global deletion of *Foxk2* results in smaller bones with reduced cortical thickness and impaired cortical bone geometry. Although cortical tissue mineral density is modestly increased, the reductions in bone size and moments of inertia indicate diminished predicted mechanical strength (**Table 4**). Ongoing studies from our lab are aiming to further elucidate if the cause of this bone loss is due to classical IGF-1/insulin signaling pathways or if there are unknown signaling partners downstream of Foxk1/2.

The major limitation of this work is that the *Prrx1^Cre^* transgenic model is not specific to osteoprogenitors in the appendicular skeleton. As a limb bud mesenchymal factor *Prrx1* expression is also found in the muscle and inguinal adipose tissue of the limbs and some regions of the brain [23, 49]. Though we have not characterized the knockout of these proteins in these tissues, some of the defects observed in our animals such as reductions in lean and fat mass could be a result of the conditional deletion of *Irs1* and *Irs2* in these tissues.

In summary, here we report for the first time the effect of the deletion of *Irs1*, *Irs2* or the combination of the two in *Prrx1^Cre^* lineage. Our data show that Irs1 and to a lesser extent Irs2 are important for longitudinal growth and cortical bone mass accrual. Furthermore, the severe bone phenotype and lack of secondary ossification centers noted in the double knockout highlights the importance of the dual nature of these proteins. Further studies are needed conditionally targeting these proteins in mature osteoblasts to fully determine the role of insulin and IGF-1 signaling in osteoblasts on whole body metabolism.

## Acknowledgements

This work was supported by funds to GAR from NIH/NICHD R01HD112474 NIH/NIGMS P20GM121301, NIH/NIAMS R03AR068095 and research funds from MaineHealth Institute for Research (MHIR). This work utilized services of the following core facilities at MHIR, Molecular Phenotyping Core, which is supported by NIH/NIGMS P30GM106391, the Physiology Core, supported by NIH/NIGMS P30GM106391 and P20GM121301, the Mouse Transgenic and In Vivo Imaging Core, which is supported by NIH/NIGMS P30GM103392 and the Histology Core supported by NIH/NIGMS P20GM121301. All cores also received support from the Northern New England Clinical and Translational Research Network NIH/NIGMS U54GM115516. This work was also supported by the UNE Center for Pain Research Histology and Imaging Core funded by the NIGMS grant number P20GM103643 and by NIH grant R01 DE020925 to LEB and NIH R21 AR066120 to CJR. I.J.K and YQ were supported by NIH/NIDDK ES-DRC grant P30DK020541. The ABSciex^®^ 6500+ QTrap Mass Spectrometer used in this study was awarded by NIH Shared Instrumentation grant 1S10 OD021798-01A1 to I.J.K. The content is solely the responsibility of the authors and does not necessarily represent the official views of the National Institutes of Health.

## Figure legends

**Figure 1 Supplemental. TUNEL staining of** *Irs1/2^cko^* **and WT distal femurs.** Histological sections were prepared and stained for either H&E (**A**) or TUNEL (**B**) and imaged at 10X magnification. *Irs1/2^cko^* femurs exhibited no distal secondary ossification center with increased cell apoptosis in this region. (Images shown from n=1/genotype)

**Figure 2 Supplemental. RNAscope in situ expression patterns of bone development markers in newborn *Irs1/2^cko^* and control long bones.** Histological sections of newborn longbones imaged at 10X magnification. H&E staining revealed the presence of proliferative, columnar, and hypertrophic chondrocytes in the newborn *Irs1/2^cko^* distal and proximal regions of the long bones (**A**)*. Irs1/2^cko^* expression patterns of the osteoblast marker *Col1a1* (**B**) and the collagen marker *Col2* (Representative images shown from n=2/genotype). (**C**) were unchanged relative to control. However, reduced expression patterns of *Co110a1* a marker of hypertrophic chondrocytes was reduced especially in the secondary ossification region (**D**). Furthermore, expression of *Sox9* an essential transcription factor in cartilage development was also reduced in *Irs1/2^cko^* long bones (**E**) (Images shown from n=1/genotype).

**Figure 3 Supplemental. Glucose and insulin tolerance at 16 weeks of age.** Glucose tolerance tests (GTT) in *Irs1^cko^*, *Irs2^cko^* and *Irs1/2^cko^* female (**A**) and male (**B**) mutant and littermate control mice. *Irs1/2^cko^* males and to a lesser extent female mice exhibited trends for increased glucose tolerance while no effects of conditional deletion of *Irs1^cko^* and *Irs2^cko^* were noted. Insulin tolerance tests (ITT) in female (**C**) and male (**D**) mice revealed no significant differences in insulin tolerance in *Irs1^cko^, Irs2^cko^* or *Irs1/2^cko^* mice. n=6-12/sex/geno /strain; *, *p* < 0.05; **, *p* < 0.01; ***, *p* <0.0001; ****, *p* < 0.0001.

**Figure 4 Supplemental. Metabolomics analysis of serum from *WT* and *Irs1/2^cko^* mice at 16 weeks of age.** Supervised partial least square-discrimination analysis (PLS-DA) model comparing *WT* vs *IRS^1/2cko^* **(A)**. Metabolic pathway analysis plot. The parameters for PLS-DA of R^2^Xcum=0.282, R^2^Ycum=0.989, Q^2^cum=0.569 **(Fig. 4A)**. This indicates that the two PLS-DA axis component carry 28.2% of the variation across the 203 metabolites measured, R2Y is 0.99, meaning the model fits genotype almost perfectly using only 28% of the X variation, and the cross validated fit (Q2) is moderately high. **B)** The plot shows on the X-axis the pathway impact value (higher impact values represent more important pathways) and are generated from pathway topological analysis, the larger the circle the larger the impact. The Y-axis represents the log of the p-value and the intensity of the red color represents higher significance. The top 5 pathways are labeled on the chart, while the significance and the false discovery rate (FDR) are shown in **Table 3A** (n= 5/sex/geno/strain).

**Figure 5 Supplemental. Single cell RNA sequencing analysis.** Clusters of identified periosteal cells. A) UMAP visualization identifies distinct periosteal cell populations, including cambium and fibrous layer periosteal cells, chondroprogenitors, mature chondrocytes, fibroblasts, endothelial cells, immune cells, macrophages, T cells, leukocytes, and neural cells. B) Violin plots showing normalized expression of *Prrx1*, *Irs1*, *Irs2*, *Igf1*, *Igf1r* and *Insr* across cell populations. *Prrx1* and *Igf1* are enriched in periosteal mesenchymal cells, whereas *Igf1r* is broadly expressed across multiple cell types.

