## Supplementary material for "Irs1 and Irs2 in osteoprogenitor cells are integral for long bone growth and cortical bone mass": Tables and Figures

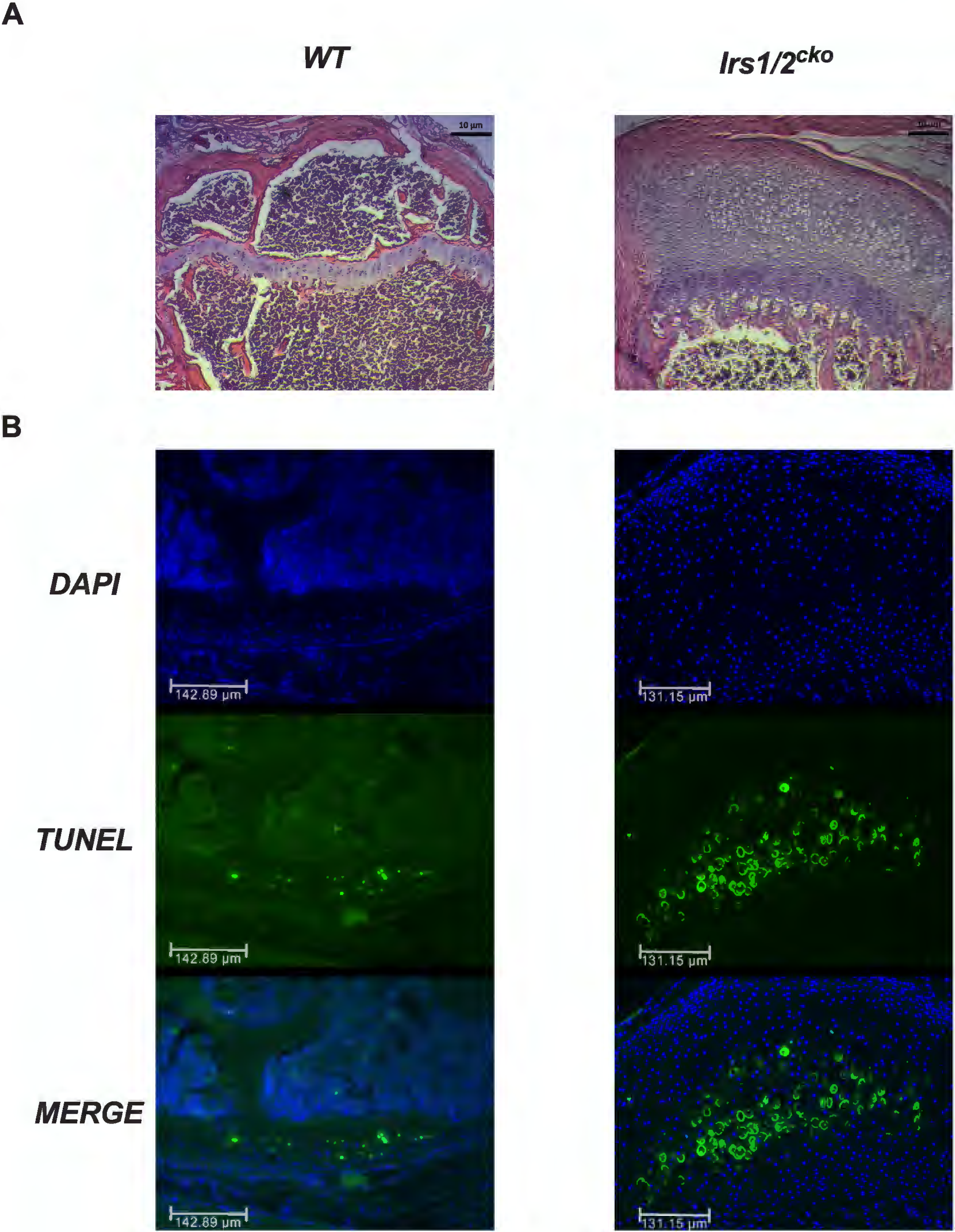

A
WT
Irs1/2$^{cko}$
10 µm
10 µm
B
DAPI
142.89 µm
131.15 µm
TUNEL
142.89 µm
131.15 µm
MERGE
142.89 µm
131.15 µm

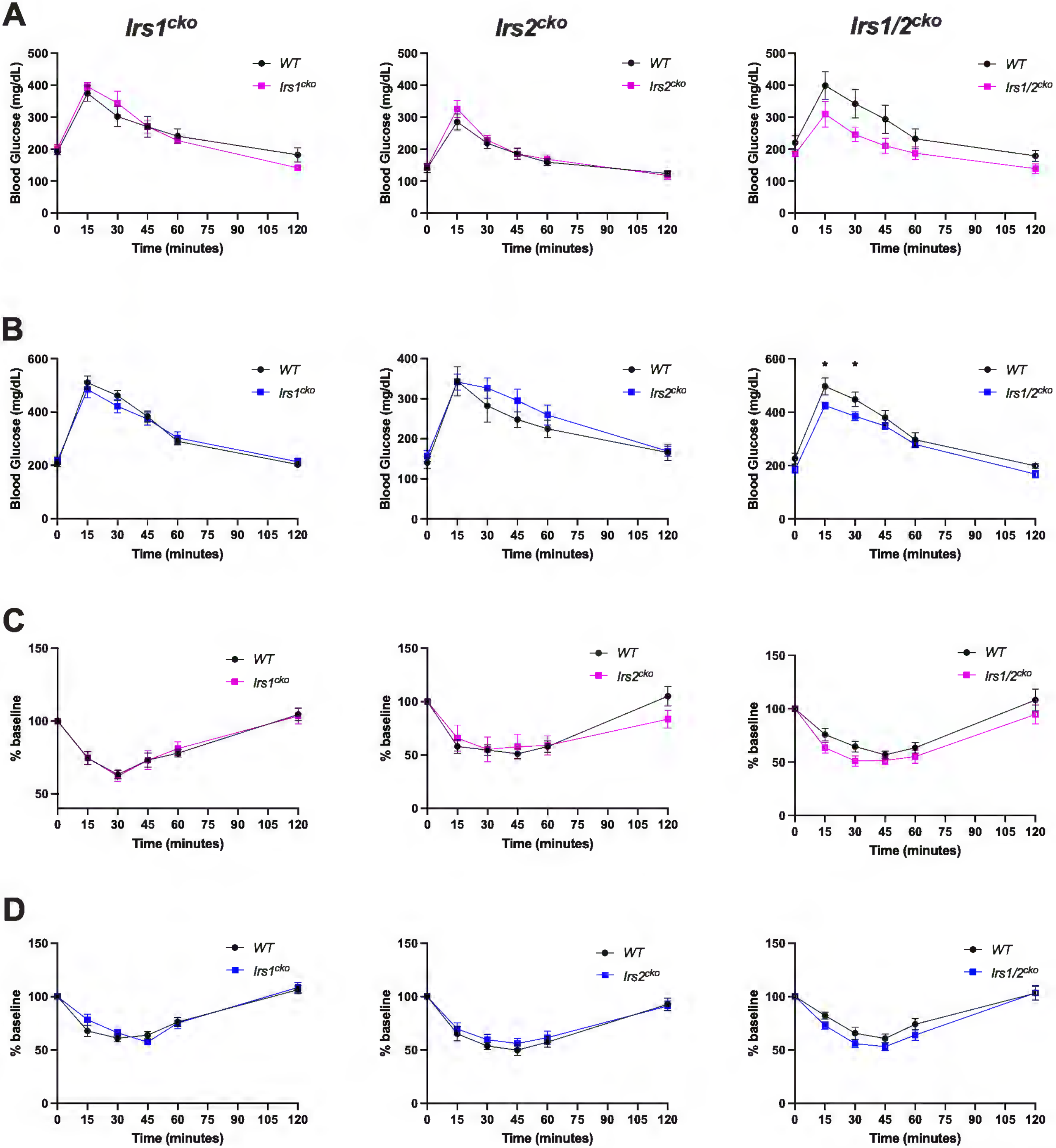

A
$Irs1^{cko}$
$Irs2^{cko}$
$Irs1/2^{cko}$
Blood Glucose (mg/dL)
0 100 200 300 400 500
Time (minutes)
0 15 30 45 60 75 90 105 120
WT
$Irs1^{cko}$
Blood Glucose (mg/dL)
0 100 200 300 400 500
Time (minutes)
0 15 30 45 60 75 90 105 120
WT
$Irs2^{cko}$
Blood Glucose (mg/dL)
0 100 200 300 400 500
Time (minutes)
0 15 30 45 60 75 90 105 120
WT
$Irs1/2^{cko}$
B
Blood Glucose (mg/dL)
0 200 400 600
Time (minutes)
0 15 30 45 60 75 90 105 120
WT
$Irs1^{cko}$
Blood Glucose (mg/dL)
0 100 200 300 400
Time (minutes)
0 15 30 45 60 75 90 105 120
WT
$Irs2^{cko}$
Blood Glucose (mg/dL)
0 200 400 600
* *
Time (minutes)
0 15 30 45 60 75 90 105 120
WT
$Irs1/2^{cko}$
C
% baseline
50 100 150
Time (minutes)
0 15 30 45 60 75 90 105 120
WT
$Irs1^{cko}$
% baseline
0 50 100 150
Time (minutes)
0 15 30 45 60 75 90 105 120
WT
$Irs2^{cko}$
% baseline
0 50 100 150
Time (minutes)
0 15 30 45 60 75 90 105 120
WT
$Irs1/2^{cko}$
D
% baseline
0 50 100 150
Time (minutes)
0 15 30 45 60 75 90 105 120
WT
$Irs1^{cko}$
% baseline
0 50 100 150
Time (minutes)
0 15 30 45 60 75 90 105 120
WT
$Irs2^{cko}$
% baseline
0 50 100 150
Time (minutes)
0 15 30 45 60 75 90 105 120
WT
$Irs1/2^{cko}$

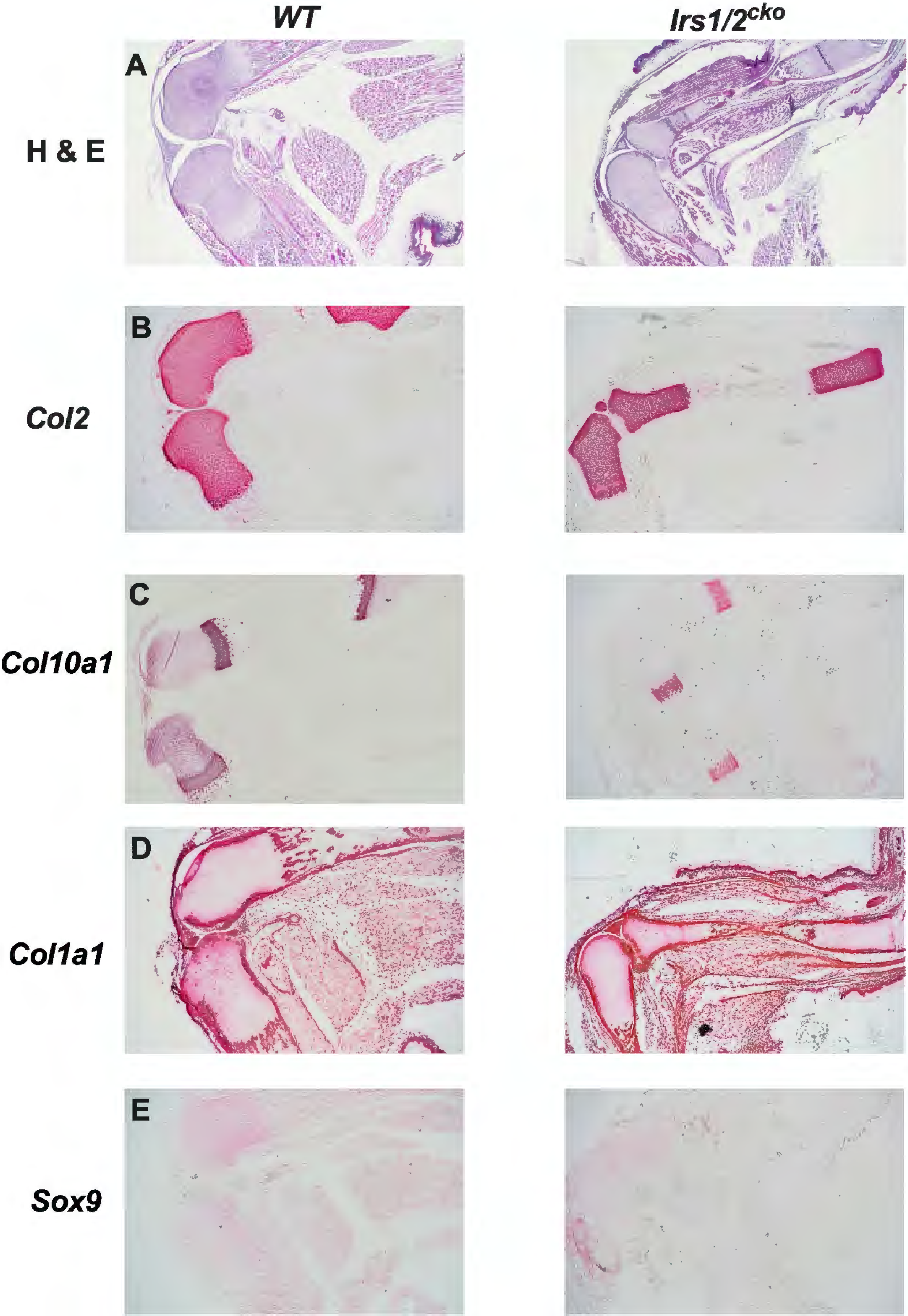

WT
Irs1/2^cko
H & E
A
Col2
B
Col10a1
C
Col1a1
D
Sox9
E

**A**

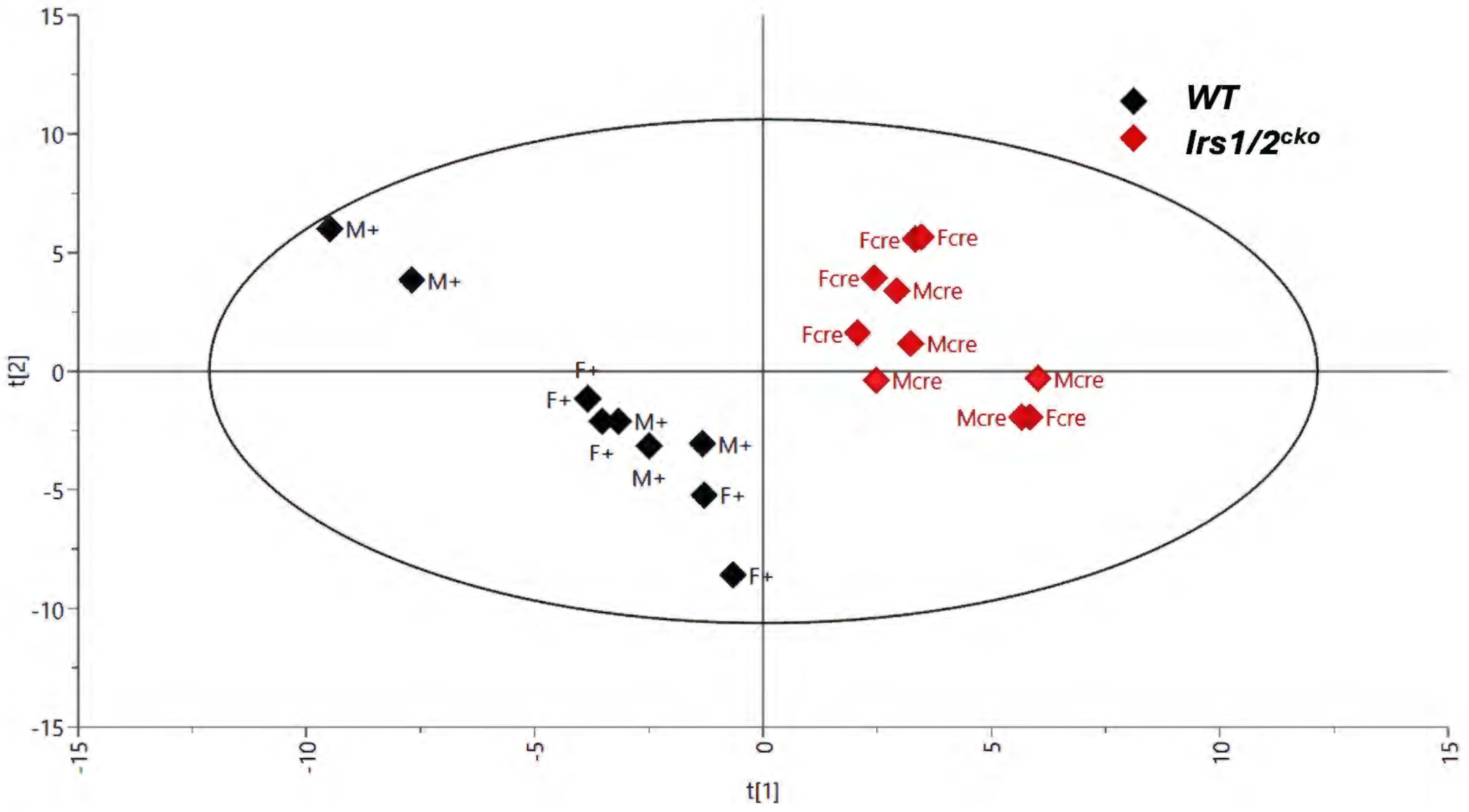

t[2]
15
10
5
0
-5
-10
-15
-15
-10
-5
0
5
10
15
t[1]
WT
$Irs1/2^{cko}$
M+
M+
F+
F+
M+
F+
M+
M+
F+
F+
Fcre
Fcre
Fcre
Mcre
Fcre
Mcre
Mcre
Mcre
Mcre
Fcre


**B**

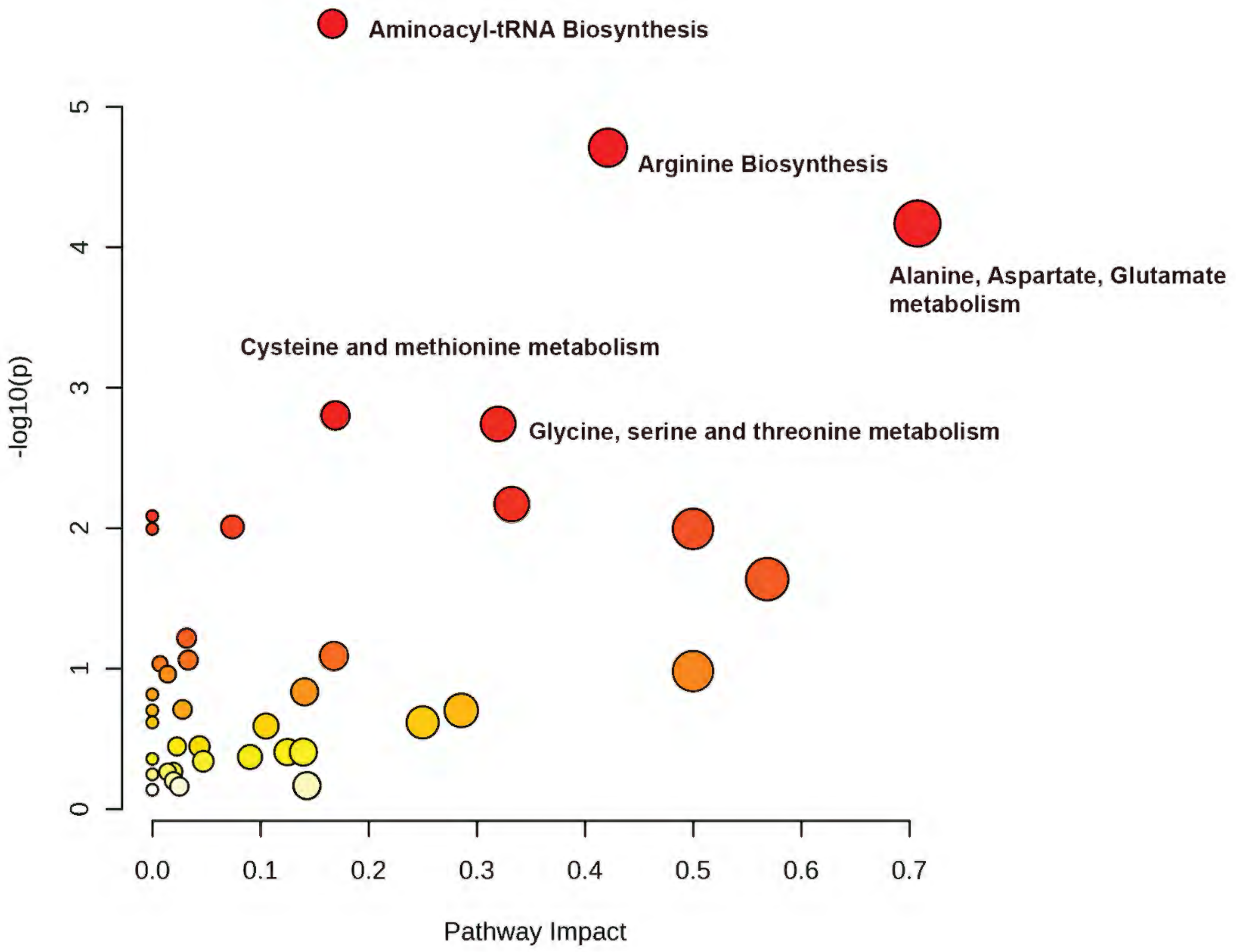

-log10(p)
5
4
3
2
1
0
0.0
0.1
0.2
0.3
0.4
0.5
0.6
0.7
Pathway Impact
Aminoacyl-tRNA Biosynthesis
Arginine Biosynthesis
Alanine, Aspartate, Glutamate metabolism
Cysteine and methionine metabolism
Glycine, serine and threonine metabolism

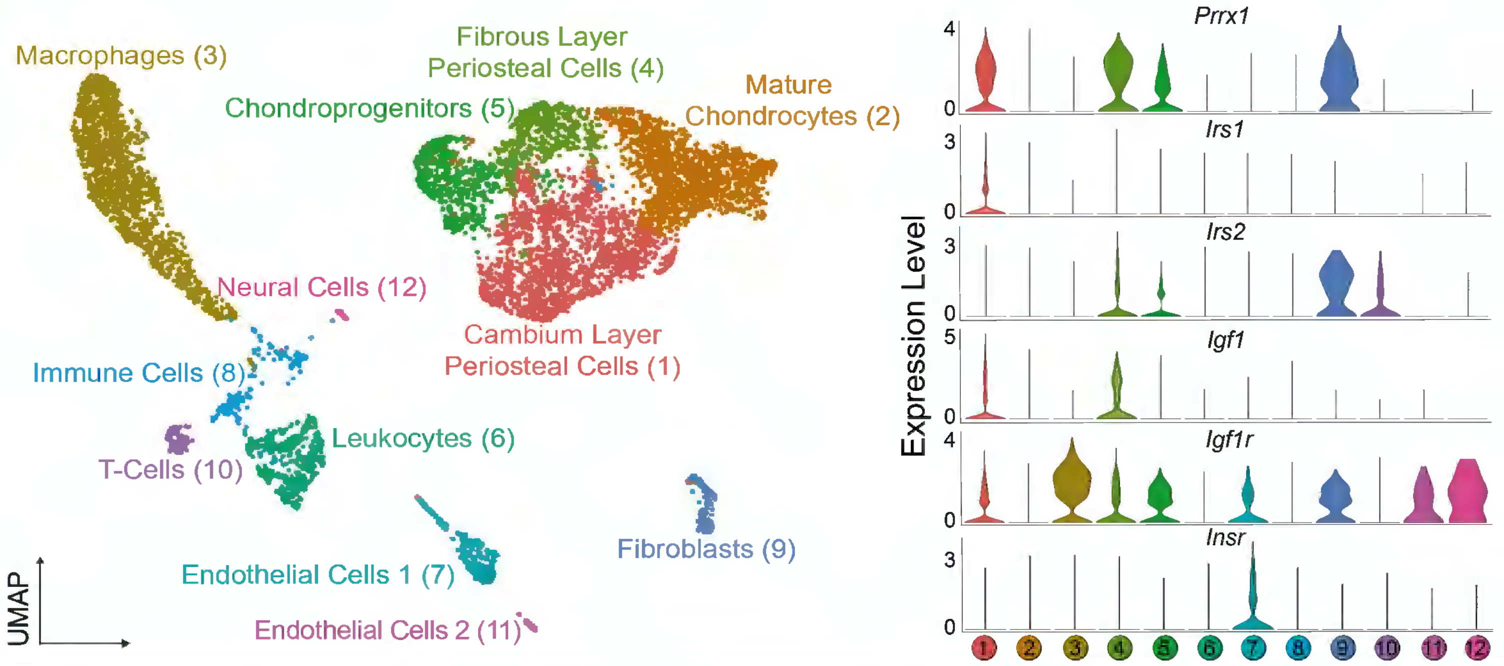

Macrophages (3)
Fibrous Layer Periosteal Cells (4)
Chondroprogenitors (5)
Mature Chondrocytes (2)
Neural Cells (12)
Cambium Layer Periosteal Cells (1)
Immune Cells (8)
Leukocytes (6)
T-Cells (10)
Fibroblasts (9)
Endothelial Cells 1 (7)
Endothelial Cells 2 (11)
UMAP
Expression Level
*Prrx1*
4
0
*Irs1*
3
0
*Irs2*
3
0
*Igf1*
5
0
*Igf1r*
4
0
*Insr*
3
0
1 2 3 4 5 6 7 8 9 10 11 12

**Table 1. Microarchitecture of *Irs* mutant and control femurs**

| **Male Distal Femur** | ***WT (n=6)*** | ***Irs1cko (n=6)*** | ***WT (n=6)*** | ***Irs2cko (n=6)*** | ***WT (n=7)*** | ***Irs1/2cko (n=6)*** |
| --- | --- | --- | --- | --- | --- | --- |
| **Tb.BV/TV (%)** | 24.5 ± 4.8 | 28.8 ± 9.1 | 19.9 ± 3.5 | 21.9 ± 3.5 | 16.1 ± 5.6 | |
| **Tb.BMD (mgHA/$cm^3$)** | 258 ± 39 | 286 ± 63 | 226 ± 30 | 243 ± 30 | 197 ± 46 | |
| **Conn.D. (1/$mm^3$)** | 210 ± 12 | 323 ± 74$^{**}$ | 122 ± 20 | 126 ± 20 | 123 ± 61 | |
| **SMI** | 1.38 ± 0.48 | 1.33 ± 0.74 | 1.84 ± 0.31 | 1.68 ± 0.31 | 2.25 ± 0.51 | |
| **Tb.N (1/mm)** | 5.70 ± 0.24 | 7.04 ± 0.84$^{**}$ | 4.70 ± 0.14 | 4.84 ± 0.14 | 4.86 ± 0.73 | |
| **Tb.Th (mm)** | 0.06 ± 0.01 | 0.06 ± 0.01 | 0.06 ± 0.01 | 0.07 ± 0.01 | 0.05 ± 0.01 | |
| **Tb.Sp (mm)** | 0.17 ± 0.01 | 0.14 ± 0.02$^{**}$ | 0.20 ± 0.01 | 0.20 ± 0.01 | 0.20 ± 0.04 | |
| **Male Midshaft** | | | | | | |
| **Ct.Ar ($mm^2$)** | 0.82 ± 0.10 | 0.54 ± 0.09$^{***}$ | 0.94 ± 0.08 | 0.88 ± 0.08 | 0.83 ± 0.11 | 0.14 ± 0.03$^{****}$ |
| **Ma.Ar ($mm^2$)** | 0.98 ± 0.09 | 0.75 ± 0.09$^{**}$ | 1.17 ± 0.18 | 1.24 ± 0.18 | 0.88 ± 0.17 | 0.02 ± 0.03$^{****}$ |
| **Tt.Ar ($mm^2$)** | 1.81 ± 0.18 | 1 .29 ± 0.14$^{***}$ | 2.11 ± 0.23 | 2.13 ± 0.23 | 1.71 ± 0.27 | 0.17 ± 0.05$^{****}$ |
| **Ct.Ar/Tt.Ar (%)** | 45.5 ± 2.7 | 41.7 ± 4.8 | 44.8 ± 2.6 | 41.7 ± 2.6$^{*}$ | 48.7 ± 2.9 | 87.4 ± 10.3$^{****}$ |
| **Ct.Th (mm)** | 0.19 ± 0.02 | 0.14 ± 0.02$^{**}$ | 0.20 ± 0.01 | 0.18 ± 0.01$^{*}$ | 0.20 ± 0.012 | 0.15 ± 0.03$^{**}$ |
| **Ct.TMD (mgHA/$cm^3$)** | 1222 ± 23 | 1178 ± 25$^{**}$ | 1199 ± 16 | 1189 ± 16 | 1224 ± 16 | 1191 ± 20$^{**}$ |
| **Female Distal Femur** | ***WT (n=7)*** | ***Irs1cko (n=7)*** | ***WT (n=6)*** | ***Irs2cko (n=8)*** | ***WT (n=7)*** | ***Irs1/2cko (n=7)*** |
| **BV/TV (%)** | 10.0 ± 3.2 | 10.3 ± 1.7 | 6.9 ± 0.9 | 8.8 ± 3.2 | 4.9 ± 2.2 | |
| **BMD (mgHA/$cm^3$)** | 148 ± 29 | 147 ± 14 | 120 ± 9.0 | 132 ± 31 | 101 ± 22 | |
| **Conn.D. (1/$mm^3$)** | 53 ± 35 | 65 ± 18 | 26 ± 6 | 42 ± 21 | 21 ± 18 | |
| **SMI** | 2.70 ± 0.44 | 2.63 ± 0.21 | 3.21 ± 0.21 | 2.85 ± 0.41 | 3.17 ± 0.36 | |
| **Tb.N (1/mm)** | 3.64 ± 0.48 | 3.90 ± 0.32 | 3.12 ± 0.29 | 3.17 ± 0.54 | 2.70 ± 0.52 | |
| **Tb.Th (mm)** | 0.055 ± 0.002 | 0.051 ± 0.003$^{*}$ | 0.059 ± 0.006 | 0.058 ± 0.007 | 0.051 ± 0.003 | |
| **Tb.Sp (mm)** | 0.28 ± 0.03 | 0.26 ± 0.02 | 0.33 ± 0.03 | 0.33 ± 0.07 | 0.39 ± 0.08 | |
| **Female Midshaft** | | | | | | |
| **Ct.Ar ($mm^2$)** | 0.71 ± 0.03 | 0.49 ± 0.03$^{****}$ | 0.78 ± 0.05 | 0.69 ± 0.09$^{*}$ | 0.67 ± 0.06 | 0.11 ± 0.01$^{****}$ |
| **Ma.Ar ($mm^2$)** | 0.73 ± 0.08 | 0.58 ± 0.03$^{***}$ | 1.04 ± 0.08 | 0.86 ± 0.15$^{*}$ | 0.67 ± 0.05 | 0.04 ± 0.02$^{****}$ |
| **Tt.Ar ($mm^2$)** | 1.44 ± 0.09 | 1.07 ± 0.04$^{****}$ | 1.82 ± 0.12 | 1.55 ± 0.23$^{*}$ | 1.34 ± 0.07 | 1.49 ± 0.02$^{****}$ |
| **Ct.Ar/Tt.Ar (%)** | 49.6 ± 2.4 | 46.1 ± 2.0$^{*}$ | 42.9 ± 1.5 | 44.7 ± 2.5 | 50.2 ± 3.3 | 76.8 ± 10.4$^{****}$ |
| **Ct.Th (mm)** | 0.19 ± 0.01 | 0.15 ± 0.01$^{****}$ | 0.18 ± 0.01 | 0.17 ± 0.01 | 0.19 ± 0.02 | 0.11 ± 0.02$^{****}$ |
| **Ct.TMD (mgHA/$cm^3$)** | 1245 ± 21 | 1200 ± 18$^{***}$ | 1198 ± 7 | 1217 ± 9$^{**}$ | 1252 ± 17 | 1162 ± 43$^{***}$ |

$^{*}$=$p<0.05$; $^{**}$=$p<0.01$;$^{***}$=$p<0.001$; $^{****}$=$p<0.0001$ WT vs cKO. BV/TV=Bone Volume Fraction; BMD=Bone Mineral Density; Conn.D=Connectivity Density; SMI=Structural Model Index; Tb.N= Trabecular Number; Tb.Th=Trabecular Thickness; Tb.Sp= Trabecular Separation; Ct.Ar= Bone Area; Ma.Ar= Medullary Area; Tt.Ar= Total Area; Ct.Ar/Tt.Ar= Bone Area Fraction; Ct.Th= Cortical Thickness; Ct.TMD= Cortical Tissue Mineral Density.

**Table 2.** Metabolic cage analysis of $Irs1^{cko}$, $Irs2^{cko}$ and *WT* male mice.

| | ***WT* (n=7)** | ***Irs1cko* (n=7)** | ***WT* (n=8)** | ***Irs2cko* (n=8)** |
|---|---|---|---|---|
| **Body Weight (g)** | 36.3 ± 4.3 | $30.5 ± 3.1^{**}$ | 45.1 ± 3.1 | 42.2 ± 4.8 |
| **Lean Mass (g)** | 25.1 ± 2.6 | $21.2 ± 1.0^{**}$ | 30.3 ± 2.3 | 29.5 ± 3.0 |
| **Fat Mass (g)** | 8.3 ± 3.6 | 6.4 ± 1.8 | 15.1 ± 2.2 | 14.1 ± 2.0 |
| **24hr Total EE (Kcal/hr)** | 0.510 ± 0.048 | $0.461 ± 0.030^{*}$ | 0.637 ± 0.091 | 0.648 ± 0.097 |
| **24hr Resting EE (Kcal/30min)** | 0.445 ± 0.051 | 0.408 ± 0.038 | 0.556 ± 0.117 | 0.577 ± 0.095 |
| **24hr Active EE (Kcal/15min)** | 0.613 ± 0.048 | $0.563 ± 0.024^{*}$ | 0.738 ± 0.089 | 0.744 ± 0.073 |
| **24hr Food consumption (g)** | 3.2 ± 0.9 | 2.7 ± 1.1 | 3.9 ± 1.4 | 4.1 ± 2.0 |
| **24hr Ambulatory Activity (m)** | 104 ± 13 | $140 ± 21^{**}$ | 140 ± 25 | 132 ± 60 |
| **24hr Ambulatory Speed (m/s)** | 0.010 ± 0.001 | $0.013 ± 0.001^{***}$ | 0.013 ± 0.001 | 0.012 ± 0.002 |

*=p<0.05; **=p<0.01; ***=p<0.001; ****=p<0.0001 WT vs cKO. EE= energy expenditure.

### Table 3A. Detailed results from the metabolomic pathway analysis

| | Total | Expected | Hits | Raw p | -log10(p) | Holm p | FDR | Impact |
|---|---|---|---|---|---|---|---|---|
| Aminoacyl-tRNA biosynthesis | 48 | 1.3068 | 9 | 2.55E-06 | 5.5928 | 0.0002 | 0.0002 | 0.1667 |
| Arginine biosynthesis | 14 | 0.3811 | 5 | 1.95E-05 | 4.7098 | 0.0016 | 0.0008 | 0.4213 |
| Alanine/aspartate/glutamate metabolism | 28 | 0.7623 | 6 | 6.77E-05 | 4.1697 | 0.0055 | 0.0019 | 0.7075 |
| Cysteine/methionine metabolism | 33 | 0.8984 | 5 | 0.0016 | 2.8023 | 0.1277 | 0.0304 | 0.1690 |
| Glycine/serine/threonine metabolism | 34 | 0.9256 | 5 | 0.0018 | 2.742 | 0.1449 | 0.0304 | 0.3198 |

As many pathways are being tested at the same time, the statistical p values from enrichment analysis are further adjusted for multiple testing. In particular, the **Total** is the total number of compounds in the pathway; the **Hits** is the matched number from the user uploaded data; the **Raw p** is the original p value calculated from the enrichment analysis; the **Holm p** is the p value adjusted by Holm-Bonferroni method; the **FDR** is the p value adjusted using False Discovery Rate; the **Impact** is the pathway impact value.

**Table 3B.** Amino Acids and derivatives in male and female $Irs1/2^{cko}$ serum

| Amino acids metabolism | Fold change | | p-value | | VIP |
| --- | --- | --- | --- | --- | --- |
| | Female | Male | Female | Male | |
| Betaine | 0.70 | 0.55 | 0.2510 | 0.0321 | 2.0 |
| Creatinine | 0.73 | 0.80 | 0.0397 | 0.2223 | 2.0 |
| 3-Methylhistidine | 0.73 | 0.65 | 0.2303 | 0.0092 | 1.9 |
| 4-aminobutyrate | 0.67 | 0.46 | 0.2957 | 0.0464 | 1.9 |
| 5-Aminolevulinic acid | 0.63 | 0.98 | 0.0041 | 0.8851 | 1.9 |
| Threonine/Homoserine | 0.92 | 0.52 | 0.7306 | 0.0103 | 1.8 |
| Aspartic acid | 0.93 | 0.61 | 0.6264 | 0.0120 | 1.8 |
| N-Methyl-glutamic acid | 0.74 | 0.42 | 0.2198 | 0.1073 | 1.7 |
| Acetyl-l-aspartic acid | 0.67 | 0.55 | 0.1857 | 0.0335 | 1.7 |
| Xanthurenic acid | 1.14 | 1.68 | 0.5594 | 0.0301 | 1.7 |
| Glutamine | 0.76 | 0.77 | 0.2057 | 0.2126 | 1.6 |
| Lysine | 0.55 | 0.98 | 0.0195 | 0.9373 | 1.6 |
| Aminoadipic acid | 0.75 | 0.51 | 0.2431 | 0.1808 | 1.5 |
| Arginine | 0.84 | 0.78 | 0.4000 | 0.1018 | 1.5 |
| O-Phospho-L-serine | 0.54 | 0.82 | 0.0551 | 0.5269 | 1.5 |
| 3-Indolepropionic acid | 0.40 | 0.36 | 0.4193 | 0.0015 | 1.5 |
| N-acetyl-histidine | 0.96 | 0.48 | 0.8491 | 0.0824 | 1.4 |
| 2,3-Diaminopropionic acid | 0.67 | 0.40 | 0.3521 | 0.2106 | 1.4 |
| Serine | 0.93 | 0.65 | 0.7223 | 0.0746 | 1.4 |
| Citrulline | 0.52 | 0.69 | 0.1692 | 0.4472 | 1.4 |
| N-Acetyl-serine | 0.83 | 0.78 | 0.3375 | 0.2473 | 1.3 |
| Homocitrulline | 1.28 | 1.32 | 0.2099 | 0.2456 | 1.3 |
| Cysteinesulfinic acid | 1.17 | 1.19 | 0.0904 | 0.4332 | 1.3 |
| Glutamic acid | 1.09 | 0.58 | 0.7304 | 0.0059 | 1.3 |
| Tryptophan | 1.60 | 1.10 | 0.1098 | 0.7678 | 1.2 |
| Hydroxytryptophol | 2.48 | 0.70 | 0.0151 | 0.6050 | 1.2 |
| Methionine | 1.00 | 0.62 | 0.9949 | 0.0604 | 1.1 |

VIP = variable importance in the projection (VIP), VIP score of ≥1 is considered significant. fold change as cKO/control, unadjusted t-test, n = 5 per sex

**Table 4.** Microarchitecture of *Foxk2*$^{-/-}$ and *WT* femurs

| | MALES | | FEMALES | |
|---|---|---|---|---|
| | ***WT*** **(n=9)** | ***Foxk2-/-*** **(n=8)** | ***WT*** **(n=8)** | ***Foxk2-/-*** **(n=6)** |
| **Femur Length** | 15.10 ± 0.09 | 15.16 ± 0.16 | 15.19 ± 0.14 | 14.58 ± 0.10** |
| **Distal Femur** | | | | |
| **Tb.BV/TV (%)** | 19.15 ± 1.72 | 15.86 ± 2.00 | 5.61 ± 0.58 | 5.31 ± 0.51 |
| **Tb.BMD (mgHA/$cm^3$)** | 187.6 ± 15.7 | 156.7 ± 17.3 | 68.1 ± 5.3 | 66.0 ± 4.6 |
| **Conn.D. (1/$mm^3$)** | 131.7 ± 15.2 | 120.0 ± 15.9 | 31.4 ± 4.6 | 32.6 ± 3.0 |
| **SMI** | 1.57 ± 0.19 | 1.90 ± 0.23 | 3.12 ± 0.13 | 3.00 ± 0.07 |
| **Tb.N (1/mm)** | 4.43 ± 0.17 | 4.25 ± 0.18 | 2.79 ± 0.07 | 2.87 ± 0.13 |
| **Tb.Th (mm)** | 0.061 ± 0.002 | 0.057 ± 0.002 | 0.052 ± 0.001 | 0.047 ± 0.003 |
| **Tb.Sp (mm)** | 0.229 ± 0.009 | 0.237 ± 0.011 | 0.367 ± 0.009 | 0.358 ± 0.019 |
| **Midshaft** | | | | |
| **Ct.Ar ($mm^2$)** | 0.901 ± 0.014 | 0.794 ± 0.032** | 0.769 ± 0.010 | 0.655 ± 0.011**** |
| **Ma.Ar ($mm^2$)** | 1.257 ± 0.044 | 1.053 ± 0.050** | 0.850 ± 0.021 | 0.646 ± 0.016**** |
| **Tt.Ar ($mm^2$)** | 2.158 ± 0.045 | 1.847 ± 0.074** | 1.619 ± 0.030 | 1.301 ± 0.026**** |
| **Ct.Ar/Tt.Ar (%)** | 41.88 ± 0.95 | 43.05 ± 0.86 | 47.52 ± 0.39 | 50.37 ± 0.34*** |
| **Ct.Th (mm)** | 0.180 ± 0.003 | 0.174 ± 0.005 | 0.186 ± 0.001 | 0.179 ± 0.001** |
| **Ct.TMD (mgHA/$cm^3$)** | 1238 ± 4 | 1249 ± 6 | 1287 ± 6 | 1306 ± 2** |
| **pMOI ($mm^4$)** | 0.518 ± 0.017 | 0.396 ± 0.028** | 0.319 ± 0.010 | 0.215 ± 0.008**** |
| **$I_{max}$($mm^4$)** | 0.349 ± 0.013 | 0.272 ± 0.017** | 0.211 ± 0.006 | 0.144 ± 0.005**** |

Avg ± SEM; *=p<0.05; **=p<0.01; ***=p<0.001; ****=p<0.0001 WT vs Mutant. BV/TV=Bone Volume Fraction; BMD=Bone Mineral Density; Conn.D=Connectivity Density; SMI=Structural Model Index; Tb.N= Trabecular Number; Tb.Th=Trabecular Thickness; Tb.Sp= Trabecular Separation; Ct.Ar= Bone Area; Ma.Ar= Medullary Area; Tt.Ar= Total Area; Ct.Ar/Tt.Ar= Bone Area Fraction; Ct.Th= Cortical Thickness; Ct.TMD= Cortical Tissue Mineral Density
